# DBT kinase is acetylated and its interaction with HDAC6 regulates circadian rhythms

**DOI:** 10.64898/2026.12.13.773667

**Authors:** Jin-Yuan Fan, Jialin Wang, Congtai Xu, Abgail Bowser, Brittany Duman, Logan Dudley, Connor Flathers, Nicholas Gaitan, Mason Harwell, Jayden Hunter, Angel Le, Nikhith Rao, Jeffrey L. Price

**Affiliations:** Division of Biological and Biomedical Systems, School of Science and Engineering, University of Missouri-Kansas City, Kansas City, MO, USA

**Keywords:** Bride of DBT, PER, CLK, PDF, ventral lateral neurons, aggresomal degradation

## Abstract

The circadian DBT kinase phosphorylates PER. One potential mechanism for DBT regulation is via post-translational modifications. In clock mutants *per°* and *Clk^Jrk^*, a slow mobility form of DBT was detected. In wild type, this slow mobility DBT was detected at ZT13 when *per* transcription is peaking. The cytosolic HDAC6 deacetylase was identified by RNAi knock-down with tim-GAL4 as one which produces slower electrophoretic mobility of DBT and arrhythmic and long period flies. Acetylated DBT is detected in wild type, *per°*, *Clk^Jrk^* and *HDAC6* RNAi flies with anti-acetyl lysine antibodies. PER, DBT and the circadian neuropeptide PDF are expressed at low levels in the lateral neurons that produce activity rhythms in UAS-*dcr2*/+; tim-GAL4>*HDAC6* RNAi flies, with only subtle effects on eye rhythms. Over-expressed DBT can further lengthen circadian period in *HDAC6* RNAi flies, and overexpressed catalytically inactive forms of HDAC6 reduce circadian rhythmicity and produce equivalent forms of DBT to *HDAC6* RNAi. Modified forms of DBT co-immunoprecipitate with HDAC6, indicating an interaction. Acetylation of DBT may alter its activity, and deacetylation may be required to mediate any changes.

## INTRODUCTION

The circadian clock regulates daily cellular and physiological activities from cyanobacteria through humans^1^. In flies and humans, the mechanism consists of a transcriptional-translational feed-back loop, in which the nuclear clock protein PERIOD (PER) negatively regulates transcription of its mRNA, so that their relative circadian cycles are essentially antiphase to other^1^. In order to establish these relative phases, it is necessary to destabilize PER initially during the mRNA accumulation phase, then stabilize it so it can accumulate and move into the nucleus, and after a time delay destabilize it to eliminate the negative feedback. In flies, degradation of PER is mediated by DBT kinase activity, wherein DBT phosphorylates PER and thereafter triggers protease activity of existing PER that has moved into the nucleus and of newly synthesized PER in the cytosol^2^. Since DBT is a messenger-independent kinase, its activity is not obviously regulated temporally, although PER interactions with the circadianly expressed *timeless* protein (TIM) stabilize PER^3^, suppress its DBT-dependent phosphorylation and degradation^4^ and regulate its nuclear translocation^5^ to provide temporal regulation of DBT’s effects on PER. Mutations that affect DBT affect circadian period in both files and mammals^6^, and mutations in the human ortholog CKIδ alter circadian period and phase^7^.

One possible mechanism for regulating DBT activity temporally is via phosphorylation of its C terminal domain, since the vertebrate orthologs of DBT (Casein kinase I δ/ε) autophosphorylate this domain, and this negatively regulates their kinase activity. We have previously shown that DBT can autophosphorylate its C terminal domain in the presence of phosphatase inhibitors^8^ or in the circadian mutants *spaghetti* (*spag*)^9^ and *bride of DBT* (*bdbt)*^10^, with eventual degradation of DBT and activation of caspase activity in the most extreme cases. But typically DBT is maintained in the dephosphorylated state throughout the day in wild type flies. In our analysis of BDBT, an uncharacterized post-translational modification of DBT was uncovered in addition to phosphorylation (figure 3B in ^10^) that leads to changes in electrophoretic mobility.

In this manuscript, the nature of this modification is addressed. We show that this modification is elevated in circadian mutants and aging flies. Our analysis of a possible role for circadian regulation of the lysosomal pathway as a consequence of our work on BDBT^11^ led to a demonstration that Histone Deacetylase 6 (HDAC6) RNAi knock-down in circadian cells leads to a similar elevation of modified DBT in fly heads, as well as circadian arrhythmicity, long periods and lower levels of DBT, PER and PDF in the central brain neurons that control free-running activity rhythms in constant darkness, with more subtle effects in the eyes. The modified forms of DBT are immunoprecipitated with antibodies to acetyl lysine, and overexpression of DBT from a transgenic *dbt* gene partially enhanced the *HDAC6* RNAi phenotypes. While overexpression of wild type HDAC6 did not affect DBT levels or circadian activity rhythms, overexpression of a mutant HDAC6 with deacetylase sites deactivated produced mostly arrhythmic flies and elevated levels of modified DBT. In addition, the transgenic DBT-MYC is not affected, and instead the modification of endogenous DBT is affected with *HDAC6* RNAi. Several modified forms of DBT co-immunoprecipitate with HDAC6-HA expressed in circadian cells. These results suggest that acetylation and interaction of DBT and HDAC6 may regulate the activity of DBT locally in circadian cells to control its daily activity. HDAC6 is a histone deacetylase in name only; it mostly deacetylates target proteins in the cytosol as they are moved to lysosomes via microtubules, and it interacts with dyneins and ubiquitinated proteins to move the ubiquitinated proteins to the aggresome, which accomplishes aggresomal degradation of proteins in the lysosome^12^

## RESULTS

### DBT exhibits elevated levels of a Post-Translational Modification in circadian mutants at different times of day and in older flies

Our immunoblot analysis of DBT in wild type, *per^o^* and *Clk^Jrk^* flies demonstrated that slow mobility forms of DBT with a Post-Translational Modification (PTM-DBT) are accumulating in the *per^o^* genotype, in the *Clk^Jrk^* genotype, and to some extent in the wild type Canton S (CS) genotype, all harvested three days after collection (Lights are illuminated from ZT0-12 and off from ZT12-24; Fig.S1). One form of DBT migrates very close to the principal form of DBT and is not resolved on lower percentage acrylamide gels. However, we have detected it before in wild type flies (e.g., Fig.4 in ^9^). For this manuscript, we employed a specific antibody to DBT that produces elevated signal for this peptide and therefore makes it easier to detect (antibody #91). This form of DBT is unlikely to be nonspecific detection of a protein that is not DBT because it appears in a temporal manner, is affected by the circadian mutants, is detected by blots that are probed only with anti-DBT (Fig. S1B), and is also detected with in an immunoprecipitation of DBT with an anti-acetyl lysine antibody that is discussed later. Additional higher molecular weight bands are also detected in figure S1B, and some of these are also possible bonafide isoforms of DBT. Flybase reports 5 different transcripts that all express the same DBT coding region in one exon, so the higher molecular weight products are not produced by differential translation or splicing.

Since we had previously shown that DBT becomes autophosphorylated in *bdbt* and *spag* mutants^9,10^, an in vitro assay was performed to determine whether the electrophoretic mobility shifts for this lower molecular weight form resulted from phosphorylation, as we have previously shown that this treatment eliminates some of the electrophoretic mobility shift due to autophosphorylation in the same assay but not all of it^10^. In Fig 1A, after treatment with lambda phosphatase, this slow mobility of the lower molecular weight form of DBT was not affected, and so the electrophoretic mobility shifts were not due to phosphorylation, just as the residual slow mobility bands in our previous analyses of *bdbt* and *spag* RNAi are not due to phosphorylation, while most of the shift is due to phosphorylation in these mutants. Surprisingly, when flies were aged two weeks after eclosion, a slow mobility form of DBT was observed at equal levels at all genotypes and time points, and it likewise was not eliminated by lambda phosphatase activity (Fig 1B, + lanes). Moreover, in sucrose gradients, the slow mobility forms of DBT sedimented with BDBT, which is a known DBT interactor^10^, at low density at all times of day while the most abundant fast mobility form did not, suggesting an interaction of the slow mobility DBTs with a BDBT-containing complex that is in fractions that contain autophagosomal pathway components (Fig. S2).

**Fig. 1.**
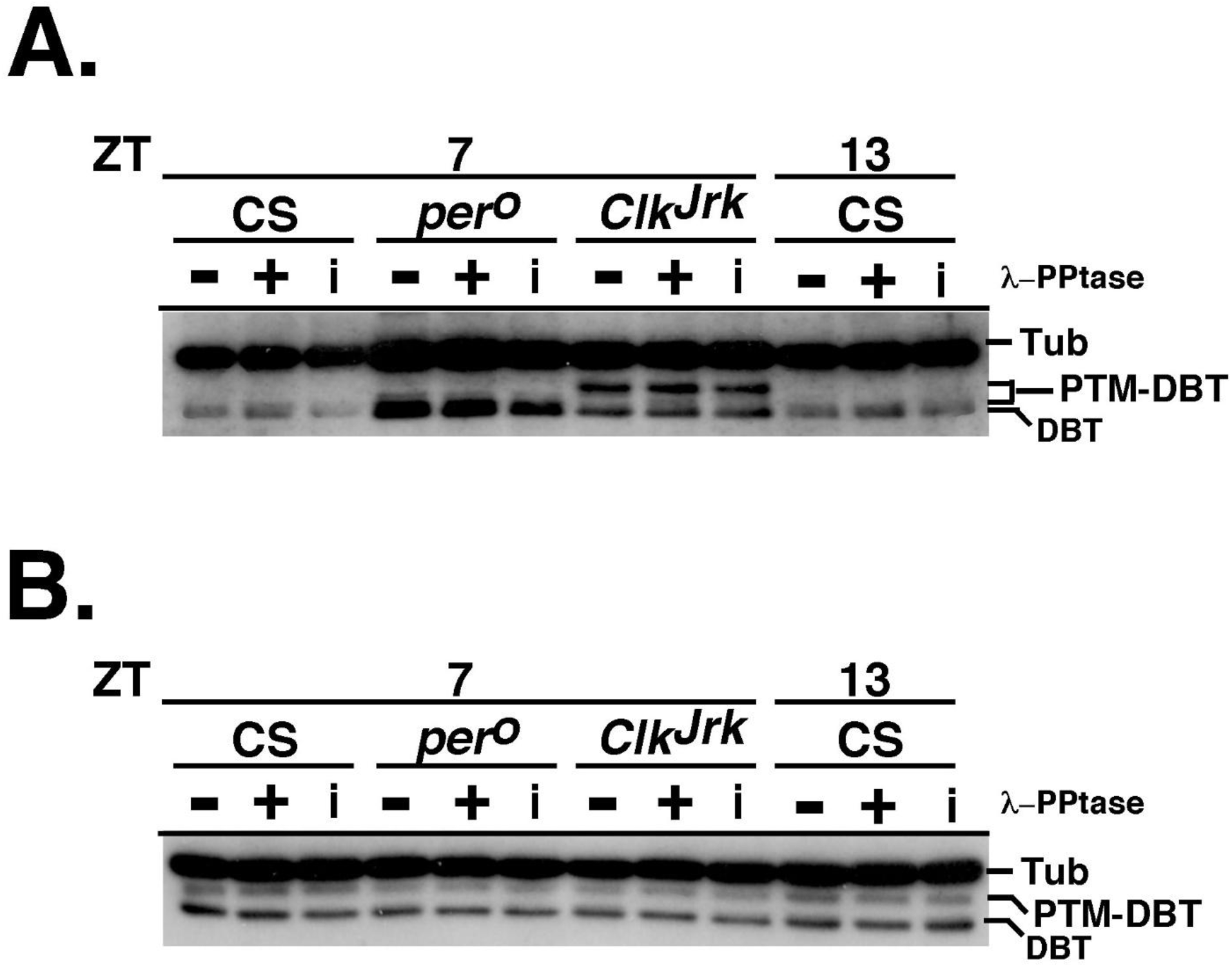
DBT post translational modification (PTM-DBT) that is not phosphorylation in wild type (Canton S; CS) and the clock mutant flies *per^o^* and *Clk^Jrk^*. (A) Newly eclosed flies were harvested three days after collection of the progeny and entrainment to 12hr:12hr Light:Dark cycles, and fly heads were collected at the indicated Zeitgeber times (lights on from ZT0-12 and off from 12-24), sonicated in λ phosphatase buffer, and incubated without phosphatase (-), with phosphatase (+) or with phosphatase and inhibitors (i) for 30 minutes at 30°C. The lysates were then subjected to immunoblot analysis with anti-DBT#91 and anti-tubulin antibodies. (B) Flies were entrained in Light/Dark cycles for two weeks after collection of the progeny, and these older flies then were harvested subjected to the treatment as described in 1A. This analysis was repeated in 3 biological replicates.

### Histone Deacetylase 6, which is involved in the aggresome degradation pathway, is essential for circadian locomotor activity and regulates the Post-Translational Modifications of DBT

Another direction for our research is the investigation of BDBT foci formation in the eyes^10,11,13^, and our most recent work has shown effects of both the circadian and visual photoreception pathways, with a requirement for Arrestins, since they do not form in Arrestin mutants^11^. Since these foci accumulated in the cytosol after dark and not during the light, and endocytic uptake of Rhodopsins is known to be triggered by light-mediated interactions with Arrestins^14,15^ we investigated possible involvement of endocytic degradation pathway components as contributors to their formation and circadian rhythms in general with knock-down of three components of this pathway – UAS-*atg 5*, -*trpml* and -*HDAC6* RNAi’s produced by the tim-GAL4 driver in combination with UAS-*dcr2*. In Table 1, *HDAC6* (Histone deacetylase 6) knock-down flies exhibited arrhythmicity (with the UAS-*dcr2*; tim-GAL4> driver) and long periods (with the UAS-*dcr2*; pdf-GAL4> driver), while *atg5* and *trpml* knock-down flies also exhibited periods that were longer with statistically significant differences from those of the control lines (see Tukey HSD multiple comparisons for Table 1).

**Table 1.** Locomotor Activity Rhythms of Flies with RNAi knock downs of endocytosis.

| Genotype | Avg Period (h) + SEM | % Rhythmic (N) |
|---|---|---|
| UAS-*atg5 RNAi* | 23.6±0.05 | 70 (30) |
| UAS-*trpml RNAi* | 23.7±0.1 | 54 (24) |
| UAS-*HDAC6 RNAi* | 23.5±0.06 | 69 (32) |
| Canton S wild type | 23.6±0.05 | 89 (45) |
| UAS-*dcr2;* tim-GAL4/+ | 24.1±0.09 | 54 (72) |
| UAS-*dcr2;* tim-GAL4>/*atg5 RNAi\** | 24.6±0.09 | 78 (37) |
| UAS-*dcr2;* tim-GAL4>/+*;trpml RNAi*/+\* | 24.9±0.05 | 97(39) |
| UAS-*dcr2;* tim-GAL4>*/HDAC6 RNAi*<sup>#</sup> |  | 0(32) |
| UAS-dcr2; tim-GAL4>/40D-UAS | 25.0±1.4 | 13 (15) |
| CyO*/HDAC6 RNAi* | 23.6±0.1 | 58(12) |
| UAS-*dcr2;* pdf-*GAL4>/HDAC6 RNAi\** | 26.9±0.1 | 95(21) |
| pdf-*GAL4>/HDAC6 RNAi\** | 24.8±0.1 | 69(26) |
| pdf-*GAL4/+* | 23.4±0.09 | 84(19) |
| UAS-*dcr2;* pdf-GAL4/+ | 23.6±0.06 | 93(14) |

Flies were entrained for at least three days to 12hr:12hr LD and then were placed in constant darkness for activity monitoring. Rhythmic flies produced clear circadian rhythms by visual inspection of the records, and a single strong peak in periodogram analysis. 104461(*atg5*) and 108831(HDAC6) RNAi insertions were on chromosome II and 45989(*trpml*) was on chromosome III. UAS-*dcr2* was an X chromosome insertion for *tim*-GAL4 and pdf-GAL4(both on chromosome II) progeny. N, the total number of flies tested. SEM, standard error of the mean. A one-way ANOVA showed that the period data has significantly significant differences (P<0.001). A Tukey HSD test with multiple comparisons showed that the periods of all knock-down genotypes marked with \* were longer with statistical significance than their component lines, and in some cases they differed significantly from each other as well. The knock-down genotype marked with # was the only one that produced no rhythmic flies. See the spreadsheet in supplementary data for all comparisons.

In Fig. 2, PER, DBT and BDBT were detected in the heads of female wild type and *HDAC6* RNAi knock-down flies. Females were used for the immunoblots of *HDAC6* RNAi knock-down and wild type flies because the detection of modified DBT was elevated in females relative to males for *HDAC6* RNAi flies (Figure S3). UAS-*dcr2*/+; tim-GAL4>/*HDAC6* RNAi female flies exhibit elevated levels of slow mobility forms of DBT at all time points harvested 2 weeks after collection (figure 2A&B; with all three antibodies applied for figure 2A and only anti-DBT for figure 2B, to clarify that these slow mobility forms are detected by anti-DBT). Immunoblot analysis of all of our experiments also addressed whether levels of DBT and BDBT were altered at four different time points during the light/dark cycle. Any changes in DBT levels were too small to reach statistical significance in 8 different experiments, while BDBT did exhibit higher levels of expression at ZT1 and ZT19 time points in the UAS-*dcr2*/+; tim-GAL4>/*HDAC6* RNAi genotype than in wild type UAS-*dcr2*/+; tim-GAL4>/+ flies (figure 2D). The levels of BDBT were generally higher in the *HDAC6* RNAi flies than in WT except at ZT7, and there were not statistically significant differences between BDBT levels at different time points within a genotype. In order to confirm that our UAS-*HDAC6* RNAi line targeted *HDAC6* RNA, real time qRT-PCR assays were performed for head RNA at four time points in an LD cycle in UAS-*dcr2*/+; tim-GAL4*/+* and UAS-*dcr2*/+; tim-GAL4>*/HDAC6* RNAi flies. Levels of *HDAC6* RNA were greatly reduced in the *HDAC6* RNAi flies and did not cycle in either genotype (Figure S4). The strong reduction with a GAL4 driver that is only expressed in circadian cells shows that HDAC6 is preferentially expressed in circadian cells. However, neither PER protein (figure 2C), Tubulin protein (Fig. 2D) nor *per* RNA (figure S4B) oscillations were strongly affected. This lack of an effect on *per* RNA in the head will be discussed later.

**Fig. 2.**
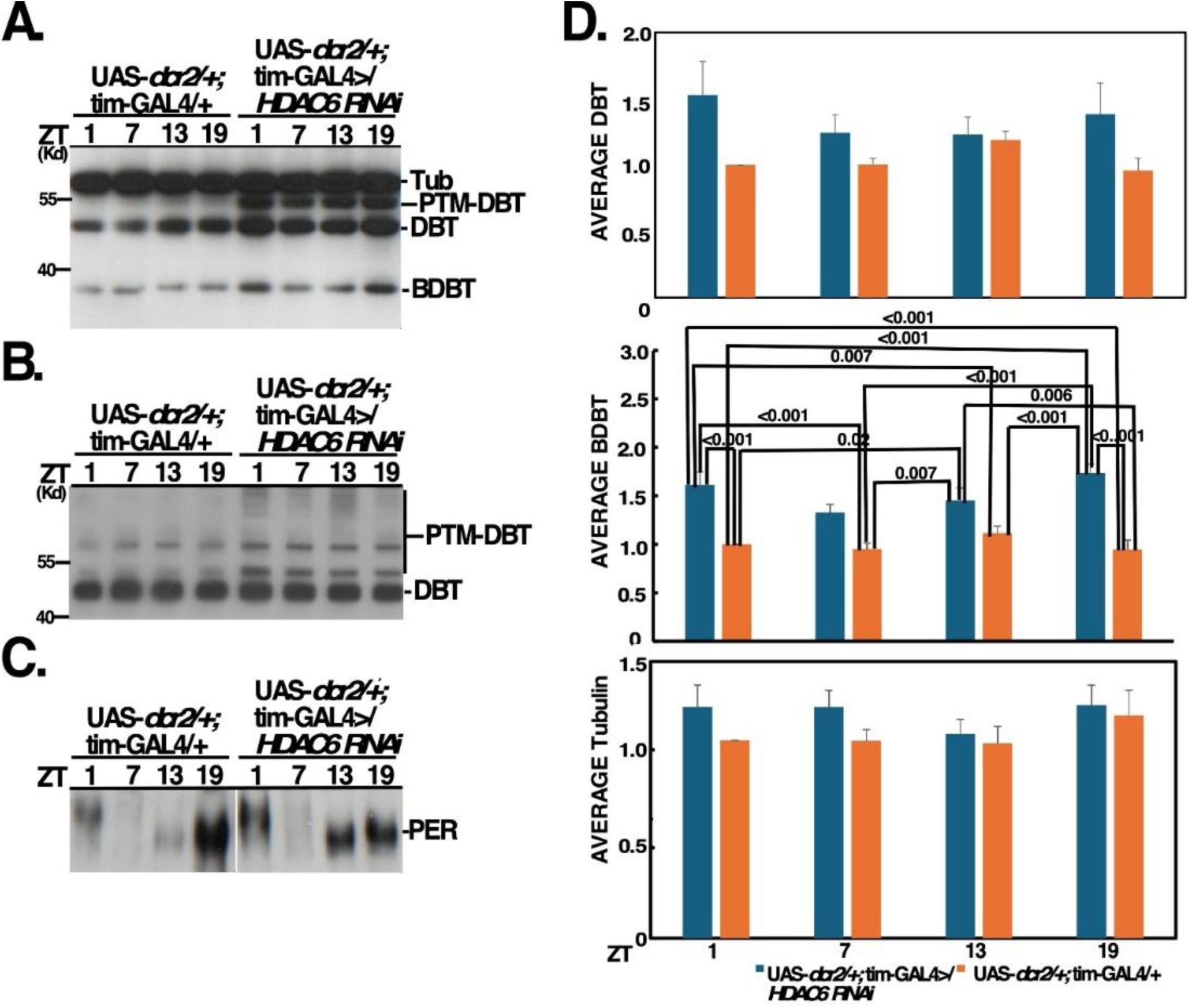
Histone Deacetylase 6 (*HDAC6*) knock down produces electrophoretic mobility shifts (Post Translational Modifications, or PTMs) for DBT, increases BDBT levels at several time points relative to WT, and does not eliminate the PER oscillation in the head. An *HDAC6* RNAi line (108831) or the Canton S line was crossed with the UAS-*dcr2*; tim-GAL4 driver. Female fly heads were harvested two weeks after collection with entrainment to a 12hr/12hr Light:Dark cycle at the indicated Zeitgeber times, homogenized in 1X Laemmli buffer, and then heated at 95°C for 5 minutes. Samples were then subjected to SDS-PAGE. A) The proteins were detected in females with anti-DBT, anti-BDBT and anti-Tubulin on a 10% SDS acrylamide gel. B) Female fly head extracts were immunoblotted with anti-DBT only on a SDS-10% acrylamide gel. C) Female fly head extracts were electrophoresed on a 5.7 % acrylamide gel and immunoblotted with anti-PER. This analysis was repeated in 8 biological replicates. D) the effect of *HDAC6* RNAi knock down was tabulated for DBT, BDBT and Tubulin levels. For each experiment, the DBT or BDBT signal was normalized to the signal for Tubulin on the same lane of the blot, and all of these signals were further normalized to the DBT (or BDBT)/tubulin signal for WT flies (UAS-*dcr2*/+; tim-GAL4/+ females) at ZT1 on the blot. For the Tubulin plot the signal for the immunoblot of each of the 8 experiment was normalized to the signal for Tubulin in the wild type sample at ZT1 on the immunoblot. The normalized averages for each timepoint and genotype calculated from the 8 experiments for each genotype at each time point are plotted here with standard error of the mean shown, and statistically significant differences for genotype-time point averages were calculated by one way ANOVA with a Tukey HSD test for each plot. BDBT in *HDAC6* RNAi flies (UAS-*dcr2*/+; tim-GAL4>/*HDAC6* RNAi) exhibited statistically significant higher levels than those in the indicated wild type flies, by one way ANOVA and a Tukey HSD test. The *HDAC6* RNAi BDBT levels at ZT 1 were higher than those for WT at all four time points (P<0.008), at ZT13 were higher than those for WT at ZT 1, 7 and 19 (P<0.03), and at ZT 19 were higher than those for WT at all four time points (P<0.001). There were not statistically significant differences for normalized BDBT levels at different time points within a genotype, and there were no statistically significant differences between normalized DBT or Tubulin levels within or between the two genotypes at any time point.

One important issue with the *HDAC6* RNAi line used here (KK 108831) is that it has two insertions of the RNAi transgene on the 2^nd^ chromosome (at 30B and 40D), and UAS insertions at the 40D locus are known to activate expression of an adjoining gene (*tiptop*) that can produce mutant effects with certain drivers^16,17^. A control for this effect is a UAS element inserted at this locus without an RNAi (40D-UAS). Activation of this responder with our UAS-*dcr2*; tim-GAL4 or tim-GAL4 drivers produced similar high levels of arrhythmicity to activation of 108831 (Tables 1 and 2). Three other *HDAC6* RNAi responders (31053 and 34072 from the BDSC and 330132 from the VDRC) did not produce substantial arrhythmicity or average periods > 25 hrs (not shown), but these lines express short hairpin RNAi’s or single copies of the RNAi produced by two copies from 108831, so their effects may not be as strong. Since the 108831 RNAi construct is reported to have no off-target RNAs, the arrhythmic locomotor activity with 108831 may be a consequence of this indirect effect at 40D and/or higher expression levels of the RNAi. However, we will present additional evidence showing elevated arrhythmicity and modified forms of DBT with overexpression of mutant coding regions for HDAC6 located outside of 40D in a subsequent section, so there is additional evidence for an effect of HDAC6 on circadian rhythms.

**Table 2.** Locomotor Activity Rhythms with HDAC6 overexpression, with or without HDAC6 RNAi knock-down and UAS-*dbt-myc* expression.

| Genotype | Avg Period (h) + SEM | % Rhythmic (N) |
|---|---|---|
| tim-GAL4>/UAS-*HDAC6-HA* A | 24.3±0.09 | 100(17) |
| tim-GAL4>/UAS-*HDAC6-HA* B | 24.8±0.08 | 65(43) |
| tim-GAL4>/UAS-*HDAC6-HA* C | 24.2±0.2 | 86 (7) |
| UAS-*HDAC6-HA* A/CyO | 24.1±0.1 | 90(10) |
| tim-GAL4>/UAS-*HDAC6<sup>H664A</sup>* | 24.6+0.3 | 77 (13) |
| tim-GAL4>/UAS-*HDAC6<sup>H237-664A</sup>* | 24.5+0.3 | 32(19) |
| tim-GAL4/+ | 23.7±0.05 | 100(20) |
| tim-GAL4>/*HDAC*6 RNAi\* | 25.5±0.1 | 85(20) |
| tim-GAL4>/40D-UAS | 25.4+0.2 | 31(16) |
| pdf-GAL80; tim-GAL4>/*HDAC6* RNAi | 23.6+0.1 | 53(17) |
| tim-GAL4>/*HDAC6* RNAi; *dbt<sup>WT</sup>-myc*/+\* | 27.3±0.4 | 53(62) |
| tim-GAL4>/*HDAC6* RNAi; *dbt<sup>K/R</sup>-myc*/+ |  | 0(45) |
| tim-GAL4>/+; *dbt<sup>WT</sup>-myc*/+ | 25.0±0.2 | 39(13) |
| tim-GAL4>/+; *dbt<sup>K/R</sup>-myc*/+ | 33.8 | 7(14) |
| CyO/*HDAC6* RNAi; *dbt<sup>K/R</sup>-myc*/+ | 23.6±0.06 | 90(29) |

Flies were entrained for at least three days to 12hr:12hr LD and then were placed in constant darkness for activity monitoring. Rhythmic flies produced clear circadian rhythms by visual inspection of the records and a single strong peak in periodogram analysis, which generated the period for each fly. UAS-*HDAC6* HA A, UAS-*HDAC6* HA B and *UAS-HDAC6* HA C are transgenic for HDAC6 expression with an HA-tag. The UAS-HDAC6 mutant lines are P element insertions on the 2<sup>nd</sup> chromosome encoding HDAC6 with histidine to alanine mutations to deactivate one of the deacetylase site (H664A) or both sites (H237A and H664A; designated H237-664A). The HDAC6 RNAi line is 108831, and the 40D-UAS line has a UAS element inserted at the 40D locus (one of the two insertion sites for 108831) to activate expression of the adjoining *tiptop* locus. These lines contain the transgene on chromosome II, with a CyO balancer chromosome for the HDAC6 HA A line generating the heterozygous control. pdfGAL80 represses tim-GAL4 activity in the 8 lateral neurons controlling locomotor activity on each side of the brain. The UAS-*dbt-myc* transgenes were stably crossed with tim-GAL4 (on chromosome III and II respectively); these two lines were crossed UAS-*HDAC6* RNAi to generate the tim-GAL4>/*HDAC6* RNAi; *dbt* <sup>WT(K/R)</sup>-*myc*/+ genotypes or to Canton S wild type flies to generate the tim-GAL4>/+; *dbt<sup>WT(K/R)-</sup>myc*/+ genotypes. The tim-GAL4 driver is balanced with CyO, and this chromosome generated the CyO/*HDAC6* RNAi; *dbt* <sup>K/R</sup>-*myc*/+ control in these crosses. N, the total number of flies tested. SEM, standard error of the mean. A one-way ANOVA showed that the period data has significantly significant differences (P<0.001). A Tukey HSD test with multiple comparisons showed that the lines marked with \* exhibited statistically significant longer periods than the control genotypes missing the driver or the RNAi or transgenic responder. Inclusion of the pdf-GAL80 repressor in the tim-GAL4>/*HDAC6* RNAi genotype eliminated the statistically significant longer period. All P values are listed in the spreadsheet in supplementary data.

Fig. S3 documents our observations that the immunoblot detections of DBT by DBT antibody are specific for DBT, that older flies exhibit more of the modified forms of DBT, and that female *HDAC6* RNAi flies show more of these forms. DBT knock down reduces the levels of the otherwise most abundant fast-migrating form of DBT while elevating the levels of the slightly slower migrating form of DBT. HDAC6 knock-down elevates the levels of the slightly slower migrating form of DBT without lowering the level of the otherwise most abundant form of DBT, and the slower migrating forms are elevated with longer collection times indicated above the lanes before head collections. The lowered levels of the otherwise most abundant fast-migrating form of DBT with DBT knock-down with either the tim-GAL4 or Actin(Act)-GAL4 driver indicate that the signal detected with this antibody is specific for DBT. The elevated levels of the slow migrating form with these drivers suggests that it is a modified form that may be targeted for degradation, the rate of which may be reduced with *HDAC6* and *dbt* RNAi, thereby elevating the level of detection for this band. Female flies exhibit more of the slower-migrating form of DBT than male flies.

As noted in the Introduction, HDAC6 is not a typical histone deacetylase. It mostly deacetylates target proteins in the cytosol as they are moved to lysosomes via microtubules, and it forms protein/protein interactions with dyneins and ubiquitinated proteins to move the ubiquitinated proteins to the aggresome, which accomplishes aggresomal degradation of proteins in the lysosome^12^. The changes in DBT mobility as a consequence of its knock-down suggest that it targets DBT for deacetylation, and that the slow mobility forms acquire their slow mobility in part via acetylation. However, mobility shifts in proteins due to acetylation are typically small and result in increased rather than decreased electrophoretic mobility^18^, so it is likely that acetylation is triggering or responding to additional modifications that enhance the mobility shift.

### Anti-acetyl lysine antibodies demonstrate that DBT is acetylated, but the large electrophoretic mobility shifts to slower migrating forms suggest that other modifications are also present

DBT, a casein kinase I δ/ε ortholog, exhibits autophosphorylation as its main post-translation modification, and this phosphorylation can inhibit its own kinase activity in mammals or trigger its degradation in flies^8,9^. However, Fig.1 shows the slow mobility forms of DBT were unresponsive to lambda phosphatase treatment, thereby showing that the slow mobility is not due to phosphorylation. Acetylation was another possible modification, since it plays a vital function in the biological process, and the effects of the deacetylase *HDAC6* RNAi on DBT mobility (Fig. 2) suggest that acetylation is involved. Polyclonal antibody against acetylated lysine was employed to immunoprecipitate DBT (Fig.3) from older CS and *Clk^Jrk^* flies at ZT7, and these immunoprecipitates showed not only two slow mobility forms (∼75Kd and <50Kd) but also the faster principal mobility form of DBT were pulled down by this antibody. Since in UAS-*dcr2/+*; tim-GAL4>/*HDAC6* RNAi knock-down flies elevated levels of slow mobility forms of DBT were detected, it is likely that without the histone 6 deacetylase activity there is enhancement of DBT acetylation, although the dramatic upward shift in mobility suggests that other modifications are also present. The other protein in the IP was indistinguishable from the mobility of the primary antigen detected in crude lysates, and this one likely contains few acetylated lysine residues (Ac) without the other modification. Since the relative intensity of the most abundant slow-migrating band (<50 Kd) to the fast-migrating band is increased in the IP relative to the crude extract, this form is either more readily immunoprecipitated by anti-acetyl lysine antibody or much of the protein in the primary band is not acetylated.

**Fig. 3.**
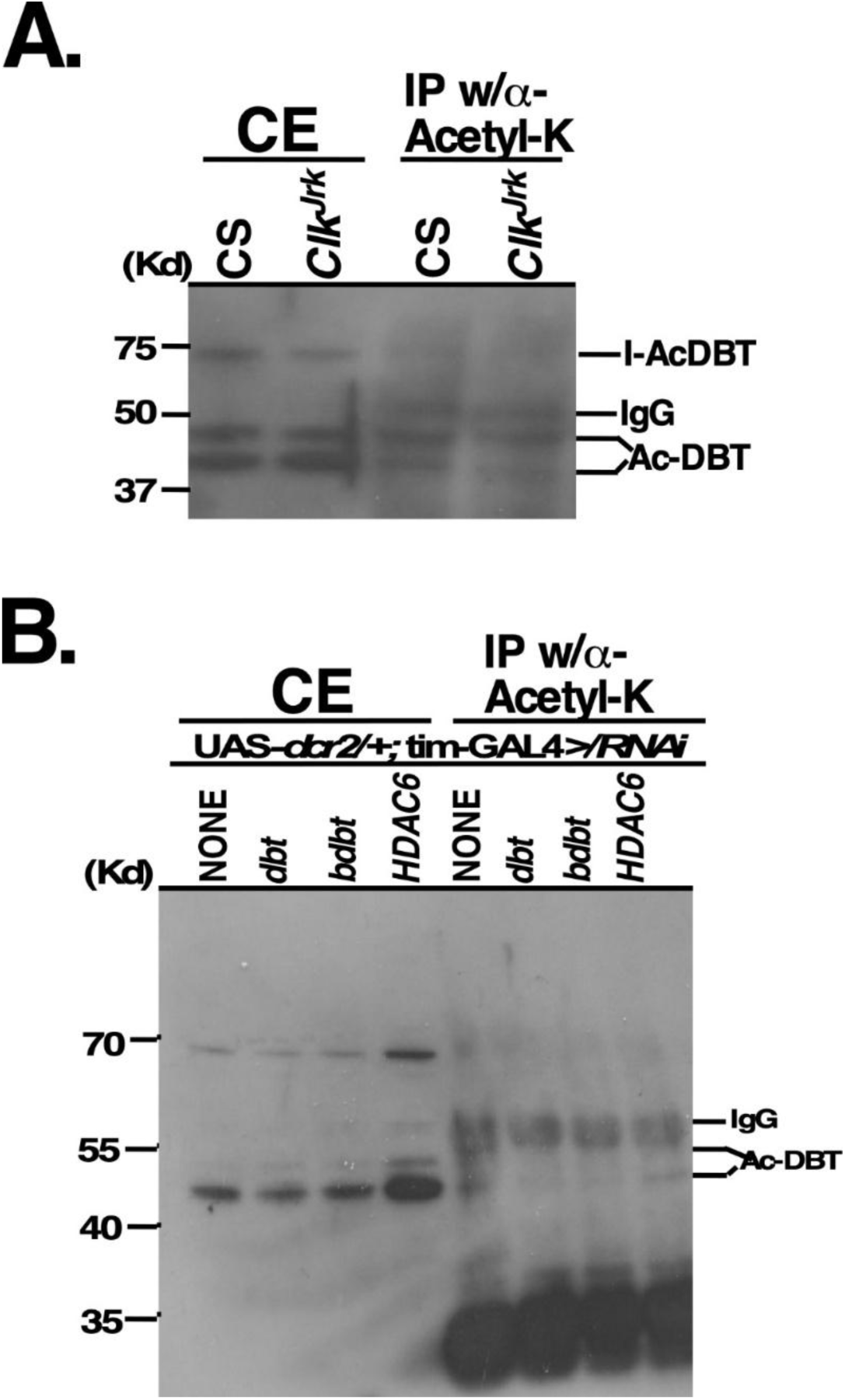
Immunoprecipitation of DBT with anti-Acetylated Lysine (α-Acetyl K) detects acetylated DBT. Flies were reared in an LD cycle for two weeks and heads were collected. (A) WT was Canton S (CS) wild type, and these were collected at ZT7. *Clk^Jrk^* progeny were collected at ZT7 as well. Lysates were prepared by sonication, and aliquots of these were run as Crude Extracts (CE). Rabbit polyclonal anti-acetylated lysine antibody was used to immunoprecipitate fly head extracts in lambda phosphatase buffer. The immunoprecipitates were washed in 1X RIPA buffer, resuspended in 1X Laemmli buffer, and were then subjected to immunoblot analysis with rabbit anti-DBT#91 antibody. Different mobilities of DBT were detected and include a fast mobility form with acetylation as likely the only modification and slower mobility forms, including an intermediate (I) 75Kd form (I-AcDBT) that includes additional modification(s) but is not as slow mobility as some of the forms detected with HDAC6 IPs in figure 7. This analysis was repeated in 2 biological replicates. (B) After collections at ZT13, crude extracts (CE) and immunoprecipitates with the polyclonal anti-acetyl lysine antibody and resuspension in RIPA buffer were run for RNAi knock-downs with the indicated UAS-RNAi construct after addition of 1XLaemmli buffer. “None” is the UAS-*dcr2*/+; tim-GAL4/+ genotype. The *HDAC6* RNAi produced the most immunoprecipitation for any of the RNAi lines.

In Fig. 2B, similar immunoprecipitations of head extracts from flies without any RNAi (None; UAS-*dcr2*/+; tim-GAL4/+) or with *dbt, bdbt* or *HDAC6* RNAi were blotted and probed with anti-DBT. These also produced DBT signal, mostly for the principal fast-migrating form. So acetylation is generally detected in wild type flies and all of these circadian mutant flies with this approach.

Since this antibody is no longer available, a monoclonal antibody against acetylated lysine was employed in the following experiment in Fig.S5. In Fig.1 and S1, wild type and clock mutants (*per°* and *Clk^Jrk^*) exhibit their DBT mobilities differently when they are young. DBT acetylation profile could be different due to the absence of clock components. When this antibody was employed to pull down these acetylated DBT, DBT from 3-day old wild type and *per°* flies was pulled down as slower mobility forms of DBT, one of which was not seen in the crude extracts, while DBT from *Clk^Jrk^* flies was pulled down as a faster mobility form at ZT7 that was seen in the crude extracts. The slow mobility forms for DBT in CS and *per°* were not seen in the crude extracts, perhaps because they are too dilute to see. At ZT13 for 3-day old flies and ZT7 for two-week old flies, the slower mobility form of DBT was pulled down from CS, *per°* and *Clk^Jrk^* flies. Taken together, these results demonstrate that circadian clock mutations and aging affect the acetylation state isoforms of DBT.

### UAS-*dcr2*/+; timGAL4>/*HDAC6* RNAi strongly reduces PER, PDF and DBT expression in the behaviorally relevant brain ventral lateral neurons, while UAS-*dcr2*; pdf-GAL4>/*HDAC6* RNAi levels are normal, thereby explaining the different behavioral effects (arrhythmicity vs long periods)

Despite the strong effects of *HDAC6* RNAi knock-down in circadian cells on locomotor activity rhythms (Table 1), PER oscillations and constitutively expressed DBT levels in heads were normal, with dramatic wild type changes in level of PER (high at ZT1 and ZT19) and electrophoretic mobility for PER (slow at ZT1) (figure 2C). Likewise, real time qRT-PCR analysis of *per* RNA levels in the heads of UAS-*dcr2*/+; tim-GA*L4/HDAC6* RNAi flies showed persistent (possibly blunted) *per* RNA oscillations (fig. S4). However, immunoblot analysis of heads detects mostly PER protein levels in the eye^19^, while activity rhythms in constant darkness are produced mostly by 8 lateral neurons on each side of the brain^20^; these lateral neurons contribute relatively little to the immunoblot signal^19^. Therefore, we analyzed expression of PER and the neuropeptide expressed by these neurons (PDF) in the lateral neurons of the brain with laser scanning confocal microscopy (figure 4A and B). In UAS-*dcr2*/+; tim-GA*L4/HDAC6* RNAi flies, both PDF and PER detections were reduced at ZT1, 7, 13 and 19. These strong effects on PER and PDF expression likely explain the strong arrhythmicity of these flies.

**Fig. 4.**
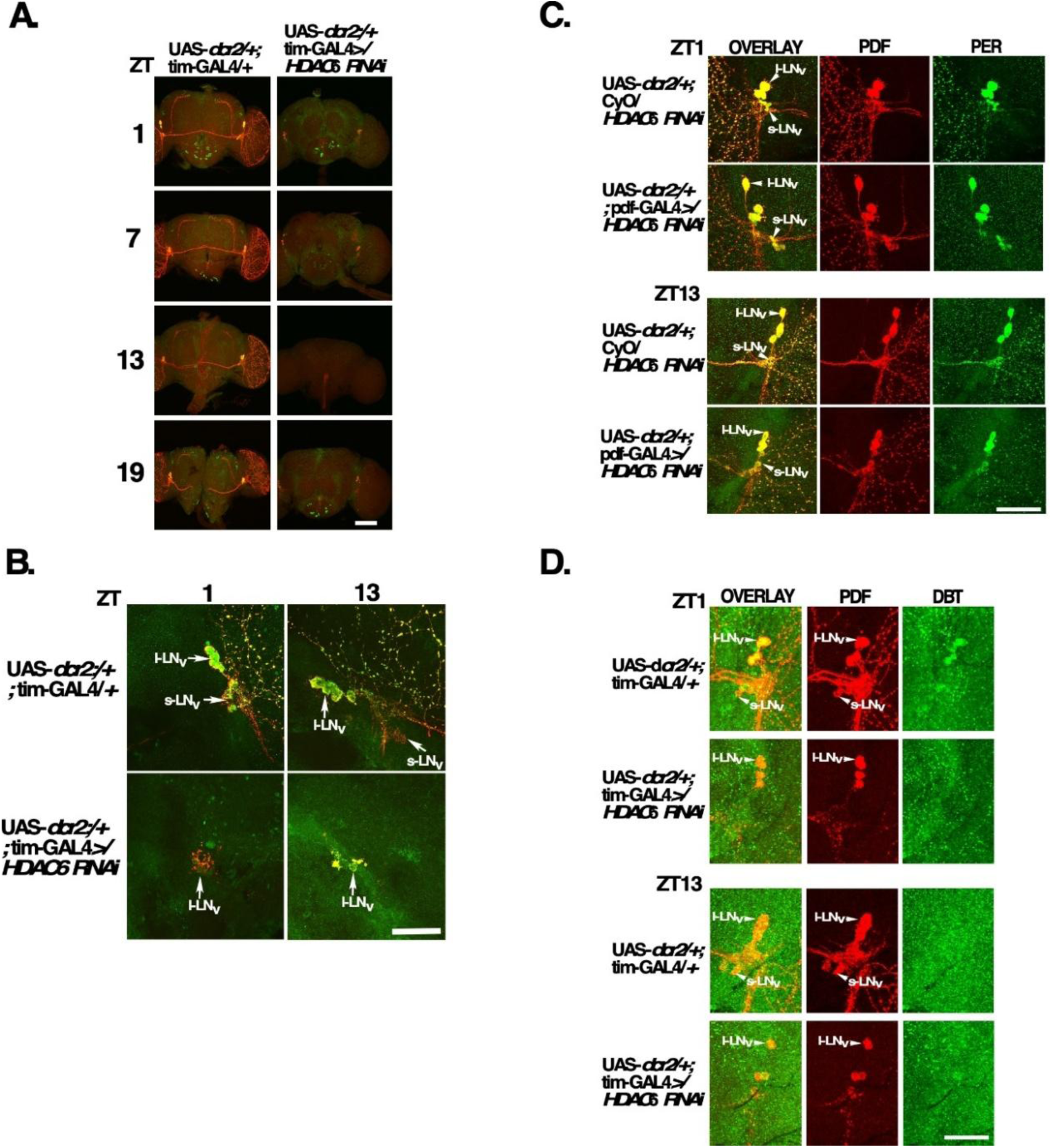
Knock down of HDAC6 with tim-GAL4 but not with pdf-GAL4 lowers circadian neuropeptide PDF, PER and DBT in brain clock lateral neurons. (A). Wild type (WT; UAS-*dcr2/+*; tim-GAL4/+) and UAS-*dcr2/+*; tim-GAL4>/*HDAC6* RNAi knock-down fly brains were collected at ZT1, 7, 13, and 19, and immunofluorescent detection of PER (yellow with PDF overlay) and PDF (red) was accomplished by confocal microscopy. The bar is 50 μm. B) ZT 1 and 13 are presented in wild type and UAS-*dcr2*; tim-GAL4>/*HDAC6* RNAi fly brains for PER (green) and PDF (red) with a zoomed image. The bar is 50 μm. S-LN_v_ is the small lateral neurons, while l-LN_v_ is the large lateral neurons. (C) PER and PDF were detected in WT progeny and UAS-*dcr2*/+; pdf-GAL4>/*HDAC6* RNAi fly brains collected at ZT 1 and 13 along with the equivalent wild type genotype. The bar is 50μm. (D) DBT and PDF were detected at ZT1 and ZT13 in WT progeny and UAS-*dcr2*/+; tim-GAL4>*/HDAC6* RNAi fly brains by confocal microscopy. The bar is 50 μm. This analysis was repeated in 2 biological replicates with multiple brains for each replicate.

Why would *HDAC6* RNAi knock-down in brain neurons lead to reduced PER and PDF levels? Potentially increased acetylation could lead to increased DBT activity in these cells, thereby targeting PER for degradation. This would lead to increased CLK activity due to less inhibition by PER, and increased CLK activity has been shown to lead to lower levels of PDF^21^, although other work has shown both positive and negative effects of CLK on PDF expression (See discussion in Gunawardhana et al.^22^). Another possibility is that the PDF cells do not develop or function properly with reduced HDAC6 in all circadian cells. However, when *HDAC6* RNAi was driven by the pdf-GAL4 driver, which is expressed only in the 8 circadian cells on each side of the brain that express the key circadian neuropeptide PDF essential for activity rhythms, the effects on PER and PDF expression were not as dramatic (figure 4C ZT1&13), but there was still an effect on circadian period, which was lengthened by over 3 hours in the presence of dicer rather than to the arrhythmia produced by the tim-GAL4 driver with dicer (Table 1 and figure 5A). The tim-GAL4 driver is a stronger driver, and this may explain the different phenotype. On the other hand, it is expressed in many more circadian cells of the brain, and these may interact with the PDF cells to lower PER and PDF expression. Nevertheless, the effects with the pdf-GAL4 driver argue that the period lengthening effects are not produced by loss of normal PDF cells, which are still present in this genotype and alone produce the longer periods.

**Fig. 5.**
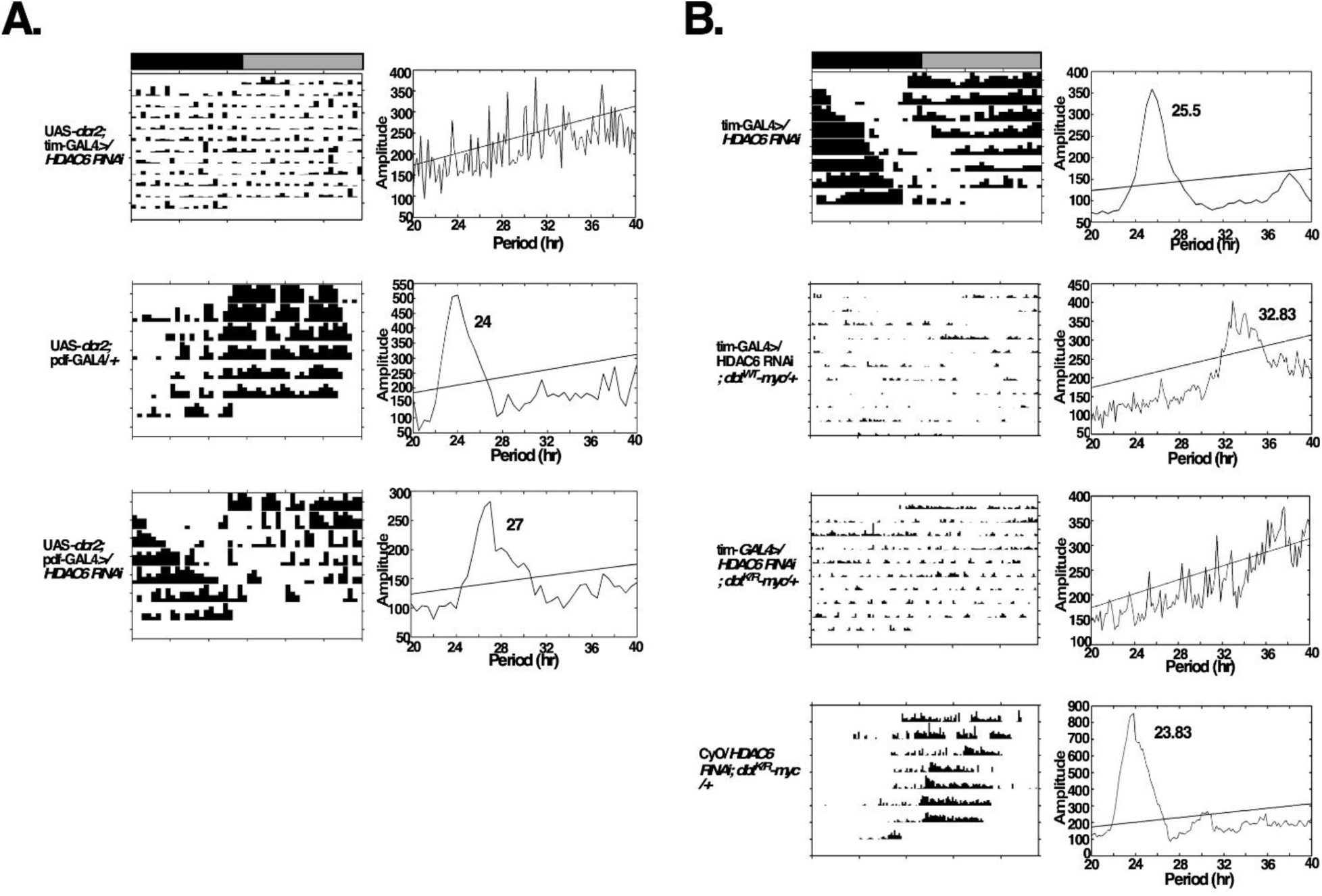
Representative activity records from flies with UAS-*dbt*-myc and/or *HDAC6* RNAi alone or together with UAS-*dcr2*; tim-GAL4, UAS-*dcr2*; pdf-GAL4 or tim-GAL4, showing lengthening of circadian period or arrhythmicity. (A)Male progeny expressing *HDAC6* RNAi driven with the tim-GAL4 or pdf-GAL4 driver and UAS-*dcr2* were collected, entrained in LD cycle for two weeks, loaded into a cuvette, and assayed in locomotor activity monitors in DD (constant darkness) for 8-10 days. Representative actogram plots and periodogram analyses for period determination are shown. The total analyses are tabulated in table 1. (B) Male progeny expressing *HDAC6* RNAi driven with the tim-GAL4 driver, alone or together with *dbt^K/R-^myc* or *dbt^WT^-myc, o*r control flies with no GAL4 driver (CyO/*HDAC6 RNA;* dbt*^K/R^-myc/+*), were collected and analyzed as in (A). The total analyses are tabulated in table 2.

When HDAC6 was knocked down, slow mobility of DBT was detected; in particular, stabilized acetylated DBTs accumulated (figure 2). Because DBT translocation between the nucleus and cytosol affects PER signal and circadian activity^23^, immunofluorescence was undertaken for DBT. For brains, we collected two-week old flies and detected DBT and PDF in the brains. In figure 4D, nuclear DBT signals are predictably higher in ZT1 as opposed to ZT13 in the wild type genotype; however, with HDAC6 knock-down with tim-GAL4, DBT and PDF signals in the cells were lower at both ZT1 and 13. Thus, PER, PDF and DBT are all low in UAS-*dcr2*/+; tim-GAL4>*/HDAC6* RNAi flies, or alternatively PER and DBT do not enter the nuclei. It is possible that HDAC6 knock-down targets a PER-DBT complex for degradation or prevents nuclear localization.

### DBT, PER and BDBT oscillations persist in the eyes of UAS-*dcr2*/+; tim-GAL4>/*HDAC6* RNAi genotype, thereby explaining the persistent PER oscillations in the head immunoblots, but the signal for β-Tubulin detected with one monoclonal antibody is dramatically elevated in this genotype

There are pronounced circadian oscillations of PER, DBT and BDBT in the eye, and knock-down of BDBT with a GMR-GAL4 driver has dramatic effects on several of these oscillations^10,11^. It was not possible to assess the effects of GMR-GAL4-driven *HDAC6* RNAi on these oscillations because this genotype produced wide-spread neurodegeneration in the eye (data not shown). The tim-GAL4 driver did not produce strong neurodegeneration, so we assessed the effects of UAS-*dcr2*/+; tim-GAL4>*/HDAC6* RNAi on DBT, PER and BDBT oscillations. In figure S6, four time points of fly heads were collected in wild type and HDAC6 knock-down. DBT nuclear-cytosolic oscillations were not dramatically affected by HDAC6 knock-down, with statistically significant differences detected at different time points with both wild type and the HDAC6 RNAi genotypes, but the overall signals of high nuclear DBT without cytosolic streaks were reduced in HDAC6 knock-down. Cytosolic streaks, which could potentially result from slower DBT transport along microtubules by reduced HDAC6, were more prominent in the *HDAC6* RNAi genotype.

In figure S7, PER and BDBT oscillations were detected simultaneously in the eyes of wild type and *HDAC6* RNAi flies with a rabbit antibody for PER and a guinea pig antibody for BDBT. In wild type flies, PER moves to the nucleus between ZT19 and 1, and BDBT accumulates in strong punctate foci in the photoreceptors between ZT 13 and 19^10^. The reduction in these BDBT foci during the day is not due to a reduction of BDBT levels because immunoblot analysis detects no change in BDBT levels in the eye^11^. Instead, the detection of BDBT in the eye becomes masked as BDBT moves into a location or complex to which the anti-BDBT does not have access^11,13^. The PER and BDBT oscillations persist in the eyes of the *HDAC6* RNAi flies. The apparent lack of changes is most likely due to the relative weakness of tim-GAL4 expression in the eye, as *bdbt* RNAi with this driver does not produce changes in PER oscillations in the eye^10^, while GMR-GAL4-driven *bdbt* RNAi does affect the oscillations of both PER and DBT^11^. The lack of effect on the eye oscillations of PER explains the robust PER oscillation that is detected in the head via immunoblot analysis, which mostly detects PER in the eye. It is also possible that the effects on behavior of UAS-*dcr2*; tim-GAL4>/*HDAC6* RNAi on circadian behavior involve other targets that are part of circadian output pathways.

Finally, we detected a dramatic difference in the detection of β Tubulin in the eyes of wild type flies and *HDAC6* RNAi flies with an anti-tubulin monoclonal antibody (Figure S8). Statistically significant higher levels of tubulin immunofluorescence were generally detected in the UAS-*dcr2*; tim-GAL4>*/HDAC6* RNAi flies than in wild type controls at all time points. These changes were only observed with an AA2 monoclonal antibody raised to human β Tubulin amino acids 412-430 and were not observed with polyclonal antibodies to Tubulin (not shown). In the analysis of Tubulin levels for figure 2D on 8 blots, the level of Tubulin detection with this antibody for each lane normalized to the detection for WT flies at ZT1 is relatively constant and does not show the dramatic elevation seen in figure S8 as a function of genotype or time, so the elevated signal seen in the HDAC6 knock down for figure S8 does not arise from higher levels of Tubulin. Since HDAC6 is known to interact with tubulin, the reduced signal in wild type may derive from a site-specific interaction of HDAC6 with tubulin filaments, which would be reduced in the *HDAC6* RNAi genotype, thereby increasing accessibility of the antibody to tubulin. Alternatively, it may arise from increased acetylation of α-tubulin in the *HDAC6* RNAi genotype, since this has been shown to be HDAC6-dependent and to alter the stability of microtubules in Drosophila neurons^24^. Since Tubulin detection is slightly increased in wild type flies at ZT19 relative to other time points, there may be a weak oscillation in wild type flies, but it did not reach statistical significance.

### Genetic interactions between HDAC6 and DBT suggest that HDAC6 modulates rhythmicity via DBT

Lines expressing transgenic DBT-MYC in circadian cells – tim-GAL4>UAS-*dbt^WT^-myc* or tim-GAL4>UAS-*dbt^K/R^-myc* (a dominant negative form of DBT that leads to long periods and arrhythmicity) - were crossed with UAS-*HDAC6* RNAi, and F1 male progeny were collected, entrained for two weeks to LD and then subjected to constant darkness for a circadian assay of locomotor activity (Table 2 and figure 5B). In addition, each UAS-*dbt-myc* transgene and the *HDAC6* RNAi was tested alone with tim-GAL4, with one copy of each. Alone with tim-GAL4, each of the UAS-*dbt-myc* or *HDAC6* RNAi lines lengthened period and reduced rhythmicity as shown previously for UAS-*dbt*^25^. Note that the effect of the *HDAC6* RNAi alone is not as strong as with the dicer gene in the genotype (mostly longer period vs complete arrhythmicity shown in Table 1). Expression of DBT^WT^-MYC together with *HDAC6* RNAi enhances the phenotype, with longer periods than with expression of UAS-*dbt-myc* or UAS-*HDAC6* RNAi alone. However, the longer periods were variable for the tim-GAL4>/UAS-*HDAC6* RNAi; UAS-*dbt^WT^-myc*/+ flies. Some flies had the typical longer period of the *HDAC6* RNAi flies (∼26 hrs) and others had longer periods ranging from 28-32 hrs (An example is shown in figure 5B).

Does *HDAC6* RNAi and DBT-MYC overexpression affect DBT levels or modification to produce these changes? In fig. 6A, the immunoblot analysis showed endogenous DBT and DBT-MYC both exhibited levels of expression comparable to those in non-*HDAC6* RNAi flies, but there were higher levels of modified endogenous DBT in tim-GAL4>/*HDAC6* RNAi*; dbt-myc*/+ and this could contribute to the longer period and reduced rhythmicity by inactivating endogenous DBT and thereby enhancing the effects of DBT^WT^-MYC, which only slightly lengthens period^25^. DBT^K/R^ expression produces very long periods and mostly arrhythmic flies, and its mutant phenotype was not detectably affected by *HDAC6* RNAi. DBT expressed from the UAS transgene (which has slower electrophoretic mobility because it has a C terminal MYC-HIS tag) was not detectably altered to a slower mobility form. One reason that endogenous DBT may be modified but not DBT-MYC-HIS is that the final amino acid in DBT is a lysine that could be the site of the acetylation. C terminal lysines are specifically targeted for deacetylation by the first deacetylase domain in HDAC6^26^. This amino acid is still present in DBT-MYC-HIS but is followed by the MYC-HIS epitope, which may mask its detection by acetylases and deacetylases. This C terminal lysine is conserved in the C terminus of mammalian CKIε/δ (figure 6B).

**Fig. 6.**
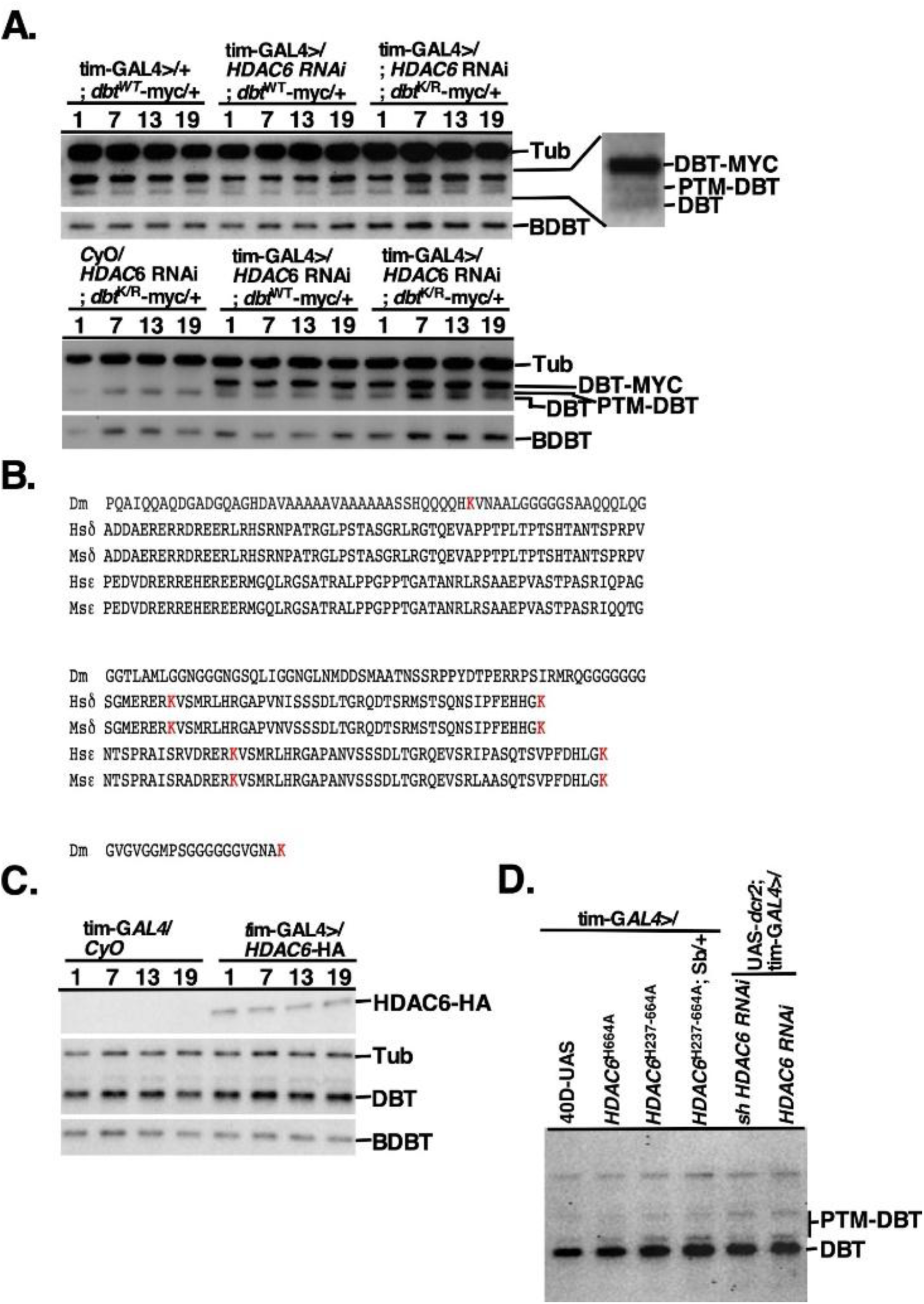
Immunoblot analysis of DBT in tim-GAL4>/*HDAC6* RNAi; UAS-*dbt-myc*/+ and tim-GAL4>UAS-*HDAC6*-HA flies shows that endogenous DBT is modified with Post-Translational Modifications (PTMs) by *HDAC6* RNAi and catalytically inactive HDAC6 expression, but not by wild type HDAC6 overexpression. (A) Female flies expressing the indicated UAS-*dbt*-*myc* gene, either alone (tim-GAL4>/+; *dbt-myc*/+) or in combination with *HDAC6* RNAi, were collected, and entrained in an LD cycle for 2 weeks. Head extracts were then prepared and analyzed via immunoblot analysis for Tubulin, DBT and BDBT. *HDAC6* RNAi did not alter the DBT-MYC mobility, but it produced slower migrating isoforms from endogenous DBT (as shown in the expanded panel on the right). (B). Drosophila, *Homo sapiens* (Hs) and mouse (Ms) CKIε/δ all contain two lysines in their C terminal domain, including a lysine at the C terminus. The MYC-HIS epitope on the transgenic protein may block access to this residue by HDAC6, while the C terminus of endogenous DBT is still affected. (C) Control flies with the CyO balancer and flies overexpressing HDAC6-HA with tim-GAL4 were collected after three days of entrainment, and head extracts were prepared and immunoblotted for HDAC6-HA with anti-HA, Tubulin, DBT and BDBT. (D) Flies expressing mutant HDAC6 enzymes with histidines in one (H664) or both (H237 and H664) deacetylase domains mutated to alanine to eliminate their deacetylase activity produce similar levels of the slightly slower migrating form of DBT to those produced by 108831 KK (*HDAC6* RNAi), while expression of 40D-UAS, which activates expression of an adjoining endogenous gene indirectly by one of the insertion sites for KK lines, or a short hairpin (sh) *HDAC6* RNAi (330132) does not. The UAS-HDAC6^H237–664A^ is inserted on the second chromosome, but the line also carries a third chromosome Sb marker, the presence or absence of which does not affect the expression of the mutant HDAC6.

### HDAC6 forms a complex with DBT that produces changing modifications of DBT, some of which are acetylated

In order to understand if HDAC6 interacts with DBT biochemically to produce the mobility changes in DBT, introduction of HA-tagged HDAC6 into the circadian cells of flies was produced with a tim-GAL4>/*HDAC6-HA* genotype. When overexpressed HDAC6 did not change rhythmicity. The periods of the overexpression genotype did not differ with statistical significance from either component line, and DBT electrophoretic mobility was not altered in crude extracts (Table 2 and multiple comparisons spread sheet for Table 2, and fig. 6C). Interestingly, a major fraction of overexpressed HDAC6 was located in early endosomal fractions together with Atg5 and a form of DBT with very slow electrophoretic mobility due to a Post-Translational Modification (PTM-DBT) after sucrose gradient centrifugation (Figure S9), suggesting that HDAC6-HA and PTM-DBT may be in the early endosomal fraction. We also expressed two mutant forms of UAS-HDAC6 generated by P element insertions on the 2^nd^ chromosome. One contained a Histidine to Alanine mutation in the second deacetylase domain (H664A) and the other contained Histdine to Alanine mutations in the first domain (H237A) as well as in a second domain, thereby inactivating both deacetylase domains (H237-664A)^27^. The line inactivating both domains (H237-664A) substantially reduced the percentage rhythmicity of flies, and expression of both these constructs with the tim-GAL4 driver elevated expression of the slow mobility form of DBT to a similar level as in the 108831 *HDAC6* RNAi line, while expression of the 40D-UAS control line did not do so (Figure 6D). While expression of the 40D-UAS does elevate arrhythmicity (Tables 1 and 2) it does not produce the molecular changes in DBT that are the focus of this paper. Because inactivation of the deacetylase domains does produce slower DBT electrophoretic mobility it is likely that acetylation is a trigger for the slower mobility forms of DBT.

A form of DBT with very slow electrophoretic mobility (∼130 Kd) was pulled-down with HDAC6-HA in some immunoprecipitations (figure 7A, 7B, and 7C), along with two faster electrophoretic mobility forms (∼55 Kd and 75Kd) that had slower mobility than the major form of DBT in some of the immunoprecipitations (figure 7C and 7D). It is possible that these slow-migrating forms of DBT may convert from one to the other in vivo or during the IP. The faster migrating forms of DBT co-migrate on the blot with an acetylated protein (figure 7D). The very slow migrating form of DBT is not detected with the anti-acetyl lysine antibody, comigrates with UAS-HDAC6-HA detected on the blot and could be covalently attached to HDAC6 although the molecular weights argue against this (Figure 7B; See Discussion). The slowest migrating form of DBT and HDAC6-HA are likely distinct proteins that just happen to comigrate on a gel, and the slowest migrating form of DBT might be highly ubiquitinated (Ubi-DBT). HDAC6 binds ubiquitinated proteins and has been shown to have ubiquitin E3 ligase activity on some substrates^28^.

**Fig. 7.**
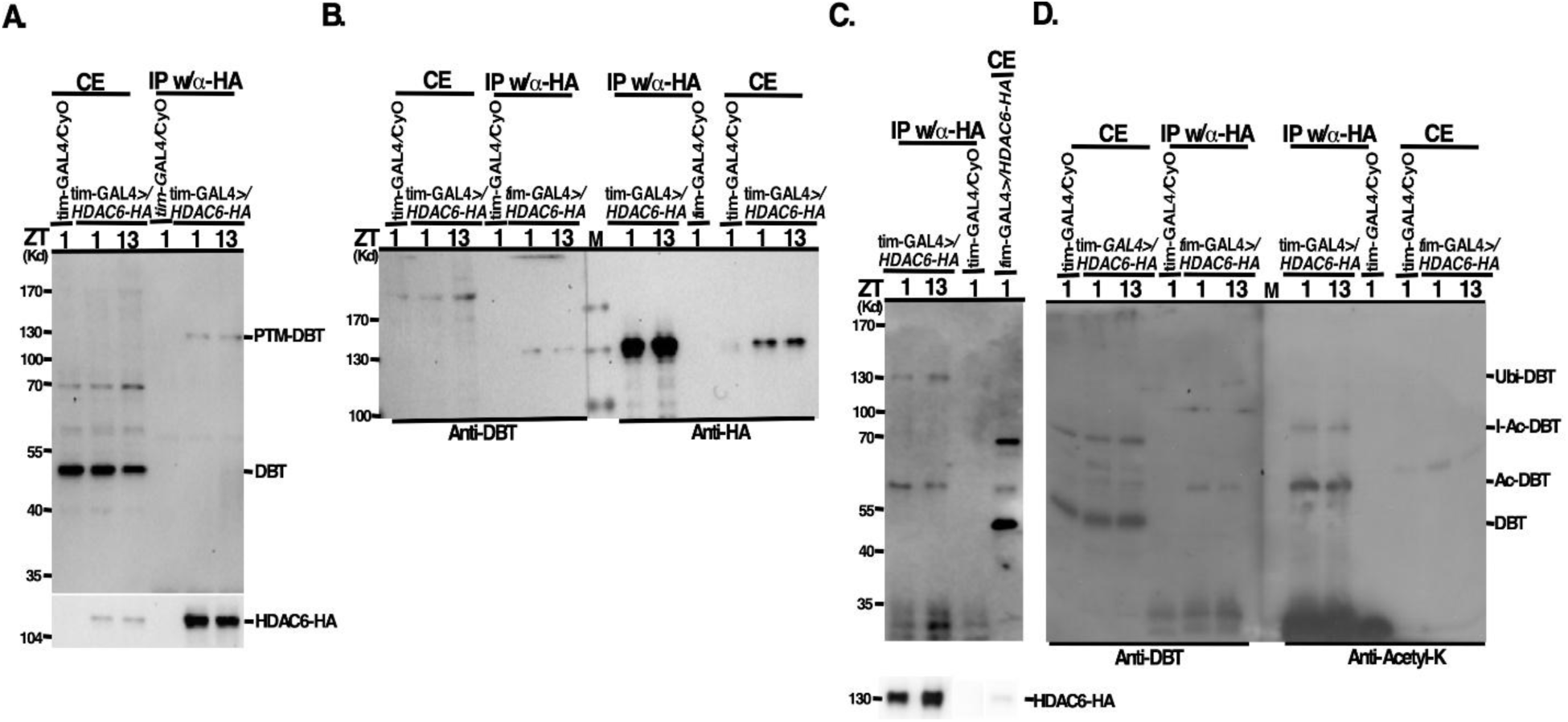
Immunoprecipitation of HDAC6-HA co-immunoprecipitates a form of DBT that co-migrates with HDAC6-HA, indicating an interaction, as well as a lower molecular weight isoforms that may also be detected by anti-acetyl lysine. Fly heads were collected at ZT1 or ZT13 from tim-GAL4/CyO or tim-GAL4>/UAS-*HDAC6-HA* flies entrained for 3 days after the flies were harvested, and immunoprecipitations with anti-HA beads were accomplished. The samples were analyzed by immunoblots of SDS-PAGE acrylamide gels. (A) A high molecular weight form of DBT (∼130Kd) is detected in the IP. CE samples are the crude extracts. (B) This high MW form of DBT co-migrates with HDAC-HA, with both analyzed on the same gel. (C) In some experiments, a lower molecular weight form of DBT (slightly >55Kd) was recovered as well, with detections as high or higher than for the higher molecular weight 130Kd form. (D) The monoclonal anti-acetyl lysine detected an antigen with a similar electrophoretic mobility to the faster mobility slow mobility (>55Kd) form, suggesting that it is an acetylated form of DBT. In addition, an ∼75Kd isoform similar to the I-Ac-DBT detected in figure 3 was detected.

In order to determine if addition of HDAC6 has an effect on the mobility and stability of DBT in vitro, we added purified human HDAC6 to crude extracts of fly heads prepared at ZT1 and ZT13. After addition, the extracts were either denatured with 1X Laemmli buffer immediately or incubated for 4 hrs before denaturation in 1X Laemmli buffer. Electrophoresis of these reactions showed two closely spaced bands for DBT in immunoblots for DBT (Fig. S10). The faster migrating band, which could be acetylated DBT, was more prevalent in the UAS-*dcr2*/+; tim-GAL4>/*HDAC6* RNAi genotype – consistent with increased acetylated DBT due to reduced deacetylation in this genotype. In UAS-*dcr2*/+; tim-GAL4>/+*; dbt* RNAi/+ flies, most of DBT was present in the slower migrating DBT band; since this RNAi is not expressed in non-circadian cells the result suggests that DBT is not highly acetylated in non-circadian cells. However, the faster migrating band was not eliminated by addition of HDAC6, so the added enzyme does not lower acetylation of DBT if this is the cause of the electrophoretic mobility shift. The abundance of multiple higher molecular weight bands detected with the DBT antibody without any addition of HDAC6 was reduced with the 4 hour incubations at ZT13, indicating that these may be targets for DBT degradation.

## DISCUSSION

The reason we initially undertook this analysis was because we found that BDBT exhibits oscillations in the eye, in which it accumulates in punctae during the night time that disappear during the day. Accumulation of these punctae is completely eliminated by mutants in the circadian clock proteins PER and DBT and by mutations in the visual transduction proteins Arrestin 1 and Arrestin 2 ^10,11^. Since Arrestins are known to mediate endocytosis of Rhodopins^14,15^, we hypothesized that an endocytic/lysosomal pathway might be involved in generation of these punctae. However, our eventual analysis in Nolan et al.^11^ showed that Arrestin1 is more likely to regulate the BDBT foci by antagonizing an inhibitory signal from Rhodopsins in the dark. In addition, our results showed that BDBT exists at constant level throughout the day via immunoblot analysis of eyes, so their apparent disappearance during the day arises from epitope masking rather than degradation in the lysosome.

Another pathway that can produce cytosolic protein punctae is protein aggregation. Aggregates are typically directed via dynein interactions with microtubules to large aggregates called aggresomes, which can be degraded by the proteasome or the autophagosome or disaggregated by chaperones. HDAC6 is one component of this pathway^12^. It binds to both ubiquitinated proteins and dyneins to mediate the transport of aggregates via microtubules to the aggresome or to mediate an HSP-90 dependent response. One *HDAC6* RNAi and expression of HDAC6 with both deacetylase domains inactivated produced a dramatic effect on Drosophila circadian activity rhythmicity (Figure 5 and Tables 1 and 2), so its effects could derive from effects that do not involve endocytosis but this aggresome pathway. If DBT is targeted by HDAC6 to aggresomes for degradation, the UAS-*dcr2*/+; tim-GAL4>*/HDAC* RNAi phenotype should be elevated DBT, and instead we detect reduced levels of DBT and PER in the lateral neurons that control circadian behavior (figure 4). However, HDAC6 also interacts with VCP to regulate an HSP-90 dependent response that could reduce degradation^29^. The reduced levels of DBT, PER and PDF in the lateral neurons in *HDAC6 RNAi* flies suggest that this degradation pathway is perturbed. Prior work has shown that HDAC6 is involved in circadian pathways, including adipogenesis^30^ and circadian rhythm alterations in cystic fibrosis mice^31^.

While HDAC6 is an acronym for Histone Deacetylase, its principal target is not Histones but cytosolic proteins. It is clear that reduction of HDAC6 activity and the circadian clock mutants *per^O^* and *Clk^Jr^*^k^ lead to elevated levels of modified forms of DBT (Figures 1-2 and 6D) that react with an anti-acetyl lysine antibody (figure 3), although the magnitude and direction of the mobility shift suggests that these genotypes produces other modifications as well. In wild type flies there is a modification that reaches a peak at ZT 13, prior to DBT and PER’s movement to the nucleus and after a daytime of elevated activity, which could lead to elevated metabolism and elevated acetylation of DBT by acetyl CoA. This could stabilize DBT or regulate its activity.

DBT exhibits alignment within the photoreceptor axons in a filament pattern before it is localized to nuclei^11^, and it is possible it interacts with HDAC6 at this point when HDAC6 is interacting with microtubules. We have looked for an effect on the daily cycle of DBT nuclear localization in HDAC6 RNAi flies and did see cytosolic filaments of DBT in this genotype at all times of day (figure S6). These could arise from reduced transport rates along these microtubules to the nuclei in photoreceptors 1-6 on the outside of the eye, due to lower HDAC6 in the microtubules in the knock down. The elevated tubulin signal obtained with one anti-tubulin monoclonal antibody (figure S8) might also derive from increased accessibility to this antibody due to reduced tubulin interaction with HDAC6 in the knock-down. It is unlikely to result directly from increased acetylation of the β-tubulin epitope because the epitope for this antibody (SNMNDLVSEYQQYQEATAD) does not include lysine. Another possible reason for the altered β-tubulin signal might be alterations in microtubule stability, since microtubule stability is known to be increased by acetylation of K394 in Drosophila α-tubulin, and this site is targeted for deacetylation by HDAC6^24^.

Depletion of HDAC6 in circadian ventral lateral neuron brain cells is accompanied by loss of rhythmicity and long periods (table 1 and table 2), most likely due to the greatly reduced levels of DBT, PER and PDF (figure 4). This reduction could be produced by degradation of a PER-DBT complex. The reason for the loss of all three circadian proteins is not known. Expression of the *HDAC6* RNAi exclusively in the ventral lateral neurons with the pdf-GAL4 driver produced long periods without the dramatic loss of expression (Table 1 and figure 4C), and prevention of *HDAC6* RNAi expression in the PDF-expressing lateral neurons with the tim-GAL4; pdf-GAL80 combination eliminated the long periods that are normally produced by tim-GAL4 (Table 2), so the effects on circadian rhythms are mediated solely within the ventral lateral neurons and do not require absence of clock protein expression.

The genetic interactions detected between overexpressed DBT and *HDAC6* RNAi (figures 5 and 6 and Table 2), as well as the protein interactions between DBT and HDAC6 detected by co-immunoprecipitation experiments (figure 7) and the effects of HDAC6 lacking deacetylase activity (Tables 1 and 2 and Figure 6D), suggest that HDAC6 directly interacts with and targets DBT to affect circadian rhythms. The interaction produces a potentially deacetylated form of DBT as well as a higher molecular weight form of DBT that comigrates with the immunoprecipitated HDAC6-HA. Since HDAC6-HA has a molecular weight of 125kd and DBT a molecular weight of 48kd, the molecular weight of this band is too low to be a covalently joined form of these two proteins. It is therefore likely that this is a polyubiquitinated form of DBT that is derived from the acetylated form of DBT detected in figure 7D, thereby explaining the variable detection of these two DBT isoforms. HDAC6 could promote further ubiquitination by ubiquitinating DBT, binding to ubiquitinated DBT, deacetylating it and promoting further ubiquitination.

An initial model for the possible pathway and effects of possible DBT interactions with HDAC6 is presented in figure 8, with the interactions of DBT with PER, BDBT and CLK, with which PER interacts, explaining why mutants in these proteins might affect the post-translational modifications exhibited by DBT at different times of day. During the latter part of the day and early part of the night, CLK and CYC bind to the many E boxes (including that of the *per* gene) and activate transcription after PER and TIM are degraded in response to light and DBT activity. While CLK is a nuclear transcription factor, newly translated CLK would be in the cytosol initially, and while there could interact transiently with PER, DBT, BDBT and HDAC6, resulting in the greatly altered modifications of DBT seen at ZT7 in the *Clk^Jrk^* and *per^O^* mutants. We propose that complexes of all 4 proteins may exist transiently in the cytosol and regulate the level of DBT modification via competitive interactions with HDAC6 and acetyl transferases. While Drosophila CLK has not been shown to be acetylated, if it is acetylated, HDAC6 could regulate this process. Highly deacetylated DBT could become ubiquitinated and subjected to proteasomal degradation as shown. Alternatively, acetylated or partially acetylated DBT could be transported by HDAC6 along microtubules to the aggresome, which accumulates outside of nuclei at the Mitotic Organizing Center, leading to accumulation of DBT and any associated BDBT in these areas (upward arrow), with possible facilitation of nuclear transport for DBT. DBT in the aggresome, together with any misfolded PER aggregates, could be fused with the lysosome for degradation. The joint activities of the proteasome and the aggresome would not lead to daily oscillations of DBT and BDBT but could regulate their overall levels. During the latter half of the night and the early morning, TIM and PER accumulate, interact with each other and with DBT, and move into the nucleus to interact with CLK and CYC and release them from the E box to deactivate transcription of *per* and other CLK-CYC dependent transcripts. HDAC6 is likely to modulate the steady state levels and localization of DBT to confer appropriate levels of DBT kinase activity. The pathway by which DBT acetylation affects the circadian mechanism and the details of the HDAC6 interaction with the circadian clock will be a target of future work.

**Figure 8.**
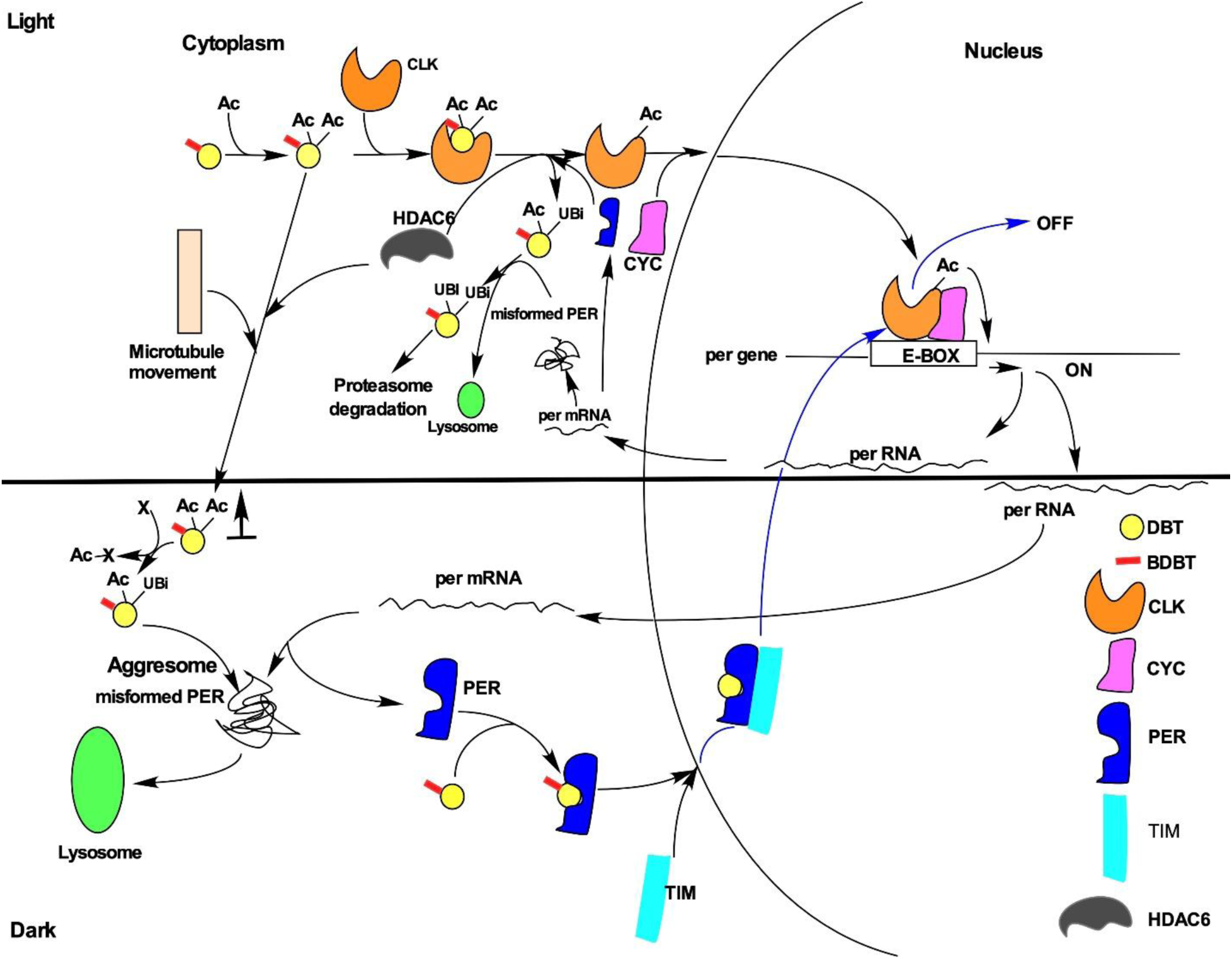
A Model for the Possible Roles of HDAC6-mediated Interactions in the Degradation and Nuclear Transport of DBT. See the Discussion section of the text.

### Limitations of the study

It is possible that the effects of our *HDAC6* RNAi knock-downs would be more extreme if the knock-down were more complete, and the effects of the 40D-UAS construct insertion on locomotor activity rhythms is a concern. While it is clear that HDAC6 regulates multiple modifications of DBT and that the deacetylase activity of HDAC6 is needed for normal modification of DBT, we have not yet determined which (if any) acetyl-lysines are targeted (although the C terminal lysine is a prime candidate). We have also not determined if DBT is ubiquitinated and if it is subjected to other modifications in response to *HDAC6* RNAi, and if this explains the lower levels of DBT that are found in the lateral neurons. There may also be effects on nuclear import of DBT.

## RESOURCE AVAILABILITY

Further information and requests for resources and reagents may be directed to and will be fulfilled by the Lead Contact.

### LEAD CONTACT

Dr. Jeffrey Price.

### Materials availability

Fly strains and antibodies generated in this study are available from the lead contact upon request.

### Data and code availability

All relevant data supporting the findings of this study are available from the lead contact upon request. This paper does not report original code.

## ACKNOWLEDGMENTS

We thank Dr. Michael Young, Dr. Jeffrey Hall, and Dr. Michael Rosbash for the Drosophila lines they have given us. We acknowledge advice from Dr. Ryan Mohan while writing this paper.

## AUTHOR CONTRIBUTIONS

Conceptualization, JYF and JP; methodology: JYF, JW, CX, AB, BD, LD, CF, NG, MH, JH, AL, NR; formal analysis: CX and JP; investigation: JYF, JW, CX, AB, BD, LD, CF, NG, MH, JH, AL, NR, JP; project administration: JYF and JP; supervision: JYF and JP; writing-original draft: JYF; writing – review and editing: JYF and JP

## DECLARATION OF GENERATIVE AI AND AI-ASSISTED TECHNOLOGIES

N/A

## KEY RESOURCES TABLE

| REAGENT OR RESOURCE | SOURCE | IDENTIFIER |
|---|---|---|
| Antibodies |  |  |
| rabbit anti-DBT #91 | Price lab (this paper) | N/A |
| guinea pig anti-BDBT #589 | Fan et al, 2013<sup>10</sup> | N/A |
| rabbit anti-PER #332 | Muskus et al, 2007<sup>25</sup> |  |
| Mouse monoclonal anti-PDF used for immunofluorescent detection | Developmental Studies Hybridoma Bank | C7 |
| Mouse monoclonal ant-tubulin | Sigma | AA2 |
| Mouse monoclonal anti-acetyl lysine | Invitrogen | Prod #: MA1-2021 |
| Rabbit Pan-acetylated lysine antibody | Thermo Fisher | Prod # PA5-16190 (no longer available) |
| Mouse monoclonal anti-HA | Invitrogen | 26183 |
| Mouse monoclonal anti-ATG5 | Thermo-Fisher | Prod#: OSA00026W |
| Anti-guinea pig HRP | American Qualex | Cat# A109PS |
| Anti-rabbit HRP | American Qualex | Cat# A102PN |
| Anti-mouse HRP | American Qualex | Cat# A108PN |
| Goat anti-rabbit IgG Alexa Fluor 488 | Invitrogen | Cat#: A11034 RRID:AB_2534117 |
| Goat anti-mouse IgG Alexa Fluor 568 | Invitrogen | Cat#: A11004 or A11031 |
| Goat ant-rabbit IgG Alexa-Fluor 568 | Invitrogen | Cat# A11036; RRID: AB_10563566 |
| Goat anti-guinea pig IgG Alexa-Fluor 488 | Invitrogen | Cat#A11073; RPID:AB_2534117 |
| Anti-HA Epitope Tag Affinity Matrix, | Biolegends | Anti-HA.11 |
| Chemicals, peptides, and recombinant proteins |  |  |
| Human HDAC6 | Reaction Biology Corporation | KDA-21-213 |
| Phosphatase and inhibitor | New England Biolabs | P0753S and PO758S |
| Experimental models: Organisms/strains |  |  |
| Drosophila/Canton S wild type flies | Michael Young lab | N/A |
| Drosophila*/Clk<sup>Jrk</sup>* | Bloomington Drosophila Stock Center | 24515 |
| Drosophila/*yper<sup>O</sup>w* | Jeffrey Hall lab | N/A |
| Drosophila/tim-GAL4 | Bloomington Drosophila Stock Center | 7126 |
| Drosophila/pdfGAL4 | Michael Rosbash lab |  |
| Drosophila/ UAS-dicer2; Pin/CyO | Bloomington Drosophila Stock Center | 24644 |
| Drosophila*/HDAC6* RNAi | VDRC | KK 108831 |
| Drosophila/*HDAC6* RNAi | VDRC | 330131 |
| Drosophila/*HDAC6* RNAi | Bloomington Drosophila Stock Center | 31053 |
| Drosophila/*HDAC6* RNAi | Bloomington Drosophila Stock Center | 34072 |
| Drosophila/40D-UAS | VDRC | 60101 |
| Drosophila/*trpml* RNAi | VDRC | GD 45989 |
| Drosophila/*atg5* RNAI | VDRC | KK 104461 |
| Drosophila/*dbt* RNAi | VDRC | GD 9241 |
| Drosophila/*bdbt* RNAi | VDRC | KK 100028 |
| Drosophila*/*UAS-*dbt<sup>WT</sup>*-myc | Muskus et al, 2007<sup>25</sup> | N/A |
| Drosophila*/*UAS-*dbt<sup>K/R</sup>*-myc | Muskus et al., 2007<sup>25</sup> | N/A |
| Drosophila/UAS-HDAC6-HA | This paper | N/A |
| Drosophila/pdfGAL80 | Michael Rosbash lab | N/A |
| Drosophila/UAS-HDAC6 H664A | Bloomington Drosophila Stock Center | 51184 |
| Drosophila/UAS-HDAC6 H237A.H664A | Bloomington Drosophila Stock Center | 51185 |
| Oligonucleotides |  |  |
| HDAC6 TaqMan assay | Applied Biosystems | DM01828330_g1 |
| PER TaqMan Assay | Applied Biosystems | CG2647-EX34 |
| RPL32 TaqMan Assay | Applied Biosystems | Dm02151827 |
| Recombinant DNA |  |  |
| HDAC6 cDNA clone | Berkley Drosophila Genome Project | LD43531 |
| pMT vector | Drosophila Genomics Resource Center |  |
| pUAST-attB vector | Drosophila Genomics Resource Center |  |
| Software and algorithms |  |  |
| SPSS Statistics version 32.0.0.0 | IBM | N/A |
| ClockLab | Actimetrics | N/A |

## EXPERIMENTAL MODEL DETAILS

This analysis employed the *Drosophila melanogaster* model system. The wild type strain was the Canton S strain (CS). The *Clk^Jrk^* and *per^o^* strains have been previously described^32,33^, and the *Clk^Jrk^* strain was obtained from the Bloomington stock center (line 24515). The pdfGAL80 and the pdfGAL4 lines were obtained from Michael Rosbash. The tim-GAl4 line (7126), the UAS-dicer2; Pin/CyO line (24644), two RNAi lines (31053 and 34072), and the two UAS-HDAC6 lines with catalytically inactive deacetylase domains (51184 and 51185) were obtained from the Bloomington stock center, and the UAS-*dcr2*; tim-GAl4, UAS-*dcr2*; pdfGAL4 and pdf-GAL80; tim-GAL4 strains were constructed by genetic crosses. *HDAC6* (KK 108831, 330131), *atg5* (KK 104461), *trpml* (KK 45989), *dbt* (9241), and *bdbt* (KK 100028) RNAi lines were obtained from VDRC stock center, as was the 40D-UAS line. Generation of the tim-GAL4>; UAS-*dbt^WT^*-myc and tim-GAL4>; UAS-*dbt^K/R^*-myc lines were generated by genetic crosses in this lab, and the myc-tagged transgenic *dbt* fly lines have been described previously^25^. The UAS-HDAC6-HA lines were constructed as described below.

## METHOD DETAILS

### Locomotor Activity Rhythms and Analysis

Progeny of fly lines and genetic crosses were collected after emergence from pupae, and only male progeny were collected for locomotor activity assays. Flies then were entrained to three days of 12hr:12hr Light/Dark cycle to synchronize their rhythms, were loaded into cuvettes, and activity records were collected in Trikinetics monitors. The assays were analyzed for periodicity with ClockLab. UAS-*dcr2*; tim-GAL4> or pdf-GAL4>/+; UAS-RNAi lines were not monitored until 7-10 days after emergence, since often full knock-down activity is often not manifest until then. Data were analyzed for at least 7 days of constant darkness. Periodogram analysis with ClockLab was used to determine period length for individual flies, and averages, Standard Error of the Mean, percentage of the flies that had rhythmicity and statistical significance are shown in the Tables.

### Phosphatase treatment

10 fly heads were collected from each genotype-time point and suspended in 1X phosphatase buffer (1 head to 7 ul of 1.1X of phosphatase buffer), sonicated and centrifuged at 10,000 rpm for 10 minutes. An aliquot of the sample was treated with no phosphatase added, with phosphatase added, or with phosphatase and phosphatase inhibitor added (NEB, MA). The reaction was done according to the manufacturer’s manual, incubated in a 30°C water bath for 2 hours, and inactivated at 65°C for 30 minutes as previously described^10^. Subsequently, the sample was then resuspended in a 1X SDS Laemmli buffer, followed by an SDS-PAGE analysis.

### Treatment of fly head extracts with human HDAC6

Female fly heads were collected and sonicated in 1X HDAC6 reaction buffer without BSA. 6 μl of sonicated extract was applied to 20 μl of reaction with or without addition of human HDAC6 (KDA-21-213 from Reaction Biology Corporation, PA). All samples were prepared on ice, and the 0 hr samples were left on ice until they were suspended in 1X Laemmli buffer and denatured at 95^ο^C for 5 minutes. The 4 hr incubations were moved to a 37°C water bath for 4 hrs and then denatured in 1X Laemmli buffer at 95°C for 5 minutes. All samples were analyzed via immunoblot analysis of a 10% SDS polyacrylamide gel with anti-DBT.

### Immunoblot analysis

An aliquot of immunoprecipitation or fly head homogenate suspended in 1X SDS Laemmli loading buffer was subjected to SDS-PAGE analysis on a 10% or 5.7% (for PER or HDAC6-HA detection) SDS-polyacrylamide gel, transferred onto a nitrocellulose membrane (GE Heath Care, MA), incubated with one or more of the primary antibodies indicated on the resource table, and then incubated with the appropriate HRP-conjugated secondary antibodies from this table. Chemiluminescence was detected with Pierce ECL 2 reagent (ThermoScientific, IL). The signal was captured by X-ray film and a BioRad phosphorimager. Quantification used the BioRad quantification software, and normalization and analysis procedures are described in the figure 2 legend.

### qRT-PCR analysis of *HDAC6* and *per* RNA in fly heads

The three indicated TaqMan assays from the Resources Table were obtained from Applied Biosystems and applied with real time quantitative RT-PCR reactions to head RNAs isolated from UAS-*dcr2*/+; tim-GAL4>*/+* and UAS-*dcr2*/+; tim-GAL4>*/HDAC6* RNAi flies. RQ values were calculated for *HDAC6* and *per*, with each of these values normalized to the level of RP49 (RPL32) detected in each sample, and these values were further normalized to the value for the average level normalized to RP49 in the UAS-*dcr2*/+; tim-GAL4>*/+* flies at ZT1.

### Immunoprecipitation of DBT

Fly heads were collected and resuspended in 200 μl of lambda-phosphatase buffer (50mM HEPES pH7.5, 100mM NaCl, 2mM DTT, 0.01% Brij35) or RIPA buffer (50mM Tris-Cl pH 7.4, 0.1% NP40, 0.25% Na deoxycholate, 150mM NaCl, 1mM EDTA, 1mM Na_3_VO_4_, 1μM NaFl) with protease inhibitors (5 μg leupeptin, 20 μg aprotinin, and 5 μg pepstatin), incubated on ice for 15 minutes, and then sonicated. The remaining buffer was added to the sample depending on the number of fly heads to produce a ratio of 1 head to 10 μl of corresponding suspension. These sonicates were centrifuged at 10,000 rpm for 10 minutes, and the supernatants were collected. These were nutated with gamma-bind sepharose beads (GE Heath Care, MA) for an hour, and after brief centrifugation the supernatants with then incubated with rabbit pan α-acetylated lysine antibody (1:150) (ThermoScientific, IL) or mouse monoclonal α-acetylated lysine antibody (Invitrogen, CA) and gamma-bind sepharose for 4 hours, or anti-HA beads (Biolegends) for the HDAC6-HA interaction assays followed by brief centrifugation and three washes with RIPA buffer and protease inhibitors. The beads were resuspended in a 50% slurry with the same buffer, to which SDS-Laemmli buffer was added to 1X. The samples were stored at -80°C for later immunoblotting.

### Detection of PER, PDF and DBT in the brain

Whole adult brains were dissected after light-dark (12hr:12hr) entrainment, fixed, permeabilized and incubated with rabbit anti-PER #332 or rabbit anti-DBT #91 and mouse anti-PDF overnight, followed by incubation with fluorescently labeled secondary antibodies (anti-rabbit immunoglobulin G Alexa Fluor 488 and anti-mouse immunoglobulin G Alexa Fluor 568) and imaging on Olympus Fluoview confocal, as previously described.^34^

### Generation of HDAC6-HA clones and transgenic flies to express HDAC6-HA

An *HDAC6* cDNA clone (LD43531) subcloned into 5’-EcoRI and 3’-XhoI of the pOT2 vector was obtained from the Berkeley Drosophila Genome Project. The *HDAC6* cDNA was partially digested with EcoRI and XhoI1 (NEB, MA), since there was an internal XhoI site within cDNA itself. The full-length fragment was separated by 0.8% agarose gel, extracted with a gel extraction kit (Qiagen, MD), and cloned into a pMT vector with the same EcoRI and XhoI digestion sites. Then, an HA tag was added with PCR primers that annealed at the 3’ end of *HDAC6*, with the reverse primer encoding the HA tag (HDAC6F: 5’-GCCTTCCAGAGCTGTGTGGAATCGCTGCAG-3’, HDAC6R: GCGCACCGGTCGCGTAGTCCGGCACGTCGTACGGGTAGTTGTTGCGCTCCAGTCGCAGGCAAATGCTG). The HA tag DNA fragment was generated by PCR reaction, and the C terminal HA tag DNA was digested and introduced into pMT *HDAC6* clone with cleavage by BamHI and AgeI restriction enzymes and ligation. The full length HDAC6-HA was subsequently subcloned into pUAST-attB vector with cleavage by EcoRI and PmeI and ligation. Successful clones were confirmed by sequencing (UMissouri core facility, MO), and HDAC6-HA transgenic fly lines were generated by Rainbow Transgenic Flies Inc (CA).

### Sucrose gradient centifugation

A sucrose gradient was generated from 10% to 50% by gradient former with buffer of 50 mM Tris pH7.5, I mM EDTA and 0.1 % NP40 (G-BioScience, Bio-Rad Model 385, Bio-Rad, CA). 100 fly heads were collected at each time point, resuspended in 200 ul of RIPA buffer with protease inhibitors, incubated on ice for 15 minutes, and then sonicated. After 10,000 rpm centrifugation for 10 minutes at 4°C, the supernatant was collected, layered onto the top of a 5 ml continuous gradient, and again centrifuged in swinging bucket SW55 Ti rotor with a speed of 37500 rpm (Beckman, CA) for over 20 hours at 4°C. 200 ul for each fraction was pipetted into a new microtube, 25 fractions were collected, and the pellet at the bottom of the tube was also collected. The pellets were later resuspended with 1X RIPA buffer, and 5XSDS Laemml buffer was added to each fraction to a final 1X concentration.

### Immunofluorescent detection of DBT, PER, BDBT and tubulin in the fly eye

Adult female flies were entrained in an LD cycle (12hr:12hr) for two weeks, and fly heads were harvested and then embedded in OTC (Ted Pella, FisherThermo) on dry ice. Fly heads were sectioned on a cryostat at -21°C and collected on slides, which were then stored in a -80°C freezer. Frozen head sections were submerged in 2% paraformaldehyde with 1XPBS for 15 minutes, followed by 2 washes in 1XPBS for 10 minutes each, and finally by one wash in 1XPBS with 0.1% Triton and 0.2%BSA for 10 minutes. The slides were then blocked in 1XPBS with 0.5% goat normal serum, 0.1% Triton and 0.2%BSA for 30 minutes. Primary antibodies were either rabbit anti-DBT (#91), rabbit anti-PER (#332), guinea pig anti-BDBT (#589), or mouse anti-Tubulin (AA2, Sigma, MO). These were incubated at room temperature overnight, washed 2 times with 1XPBS for 10 minutes each, 1 time with 1XPBS with 0.1% Triton and 0.2% BSA for 10 minutes, and then incubated with corresponding secondary antibody (1:5000) for 2.5 hrs at room temperature, followed by a repeat of the same washing as for the primary antibody. The slides were mounted with Fluoromount-G solution (Southern Biotech, AL), and eye sections were imaged on a confocal microscope (either a Zeiss Pascal or and Olympus Fluoview).

### Overexpression of HDAC6-HA and Detection of the DBT/HDAC6 Interaction

UAS-HDAC6 HA-tagged transgenic flies were crossed with flies with the tim-GAL4 driver, reared in 25°C incubators in 12hr:12hr Light-Dark cycles, and newly eclosed flies were collected and subjected to an additional three days of the same LD cycle. Thereafter, flies were put into locomotor assays, or heads were collected and subjected to immunoblotting or to immmunoprecipitation and immunoblotting as described above. For immunoprecipitation, anti-HA-beads were applied (Anti-HA.11 Epitope Tag Affinity Matrix, Biolegends, CA) and the immunoprecipitates were recovered in 1X Laemmli buffer. The immunoprecipitates were assayed for HDAC6 recovery with anti-HA (Invitrogen), DBT recovery with anti-DBT #91, and acetylated lysines with mouse monoclonal anti-acetyl lysine (Invitrogen).

## QUANTIFICATION AND STATISTICAL ANALYSIS

The statistics for the eye immunofluorescence were accomplished with IBM SPSS Statistics. Kruskal-Wallis ANOVAs were performed, coupled with multiple comparisons for all possible combinations of any two samples for each antigen (DBT, PER, BDBT and Tubulin). The results of this analysis are plotted in figures S6, S7 and S8 and are described in the figure legends. The number of eyes analyzed for each genotype-ZT timepoint is indicated inside the bars on the plots. The scoring of the sections was done by the lead author, who was blinded to sample identity, and the trends were confirmed by the scoring done by the other corresponding author.

Locomotor activity periods, qRT-PCR and immunoblot quantifications were analyzed with One-way ANOVA and Tukey-HSD tests for all possible pairwise comparisons.

## ADDITIONAL RESOURCES

N/A

