## Supplementary figures for "DBT kinase is acetylated and its interaction with HDAC6 regulates circadian rhythms"

### SUPPLEMENTAL INFORMATION

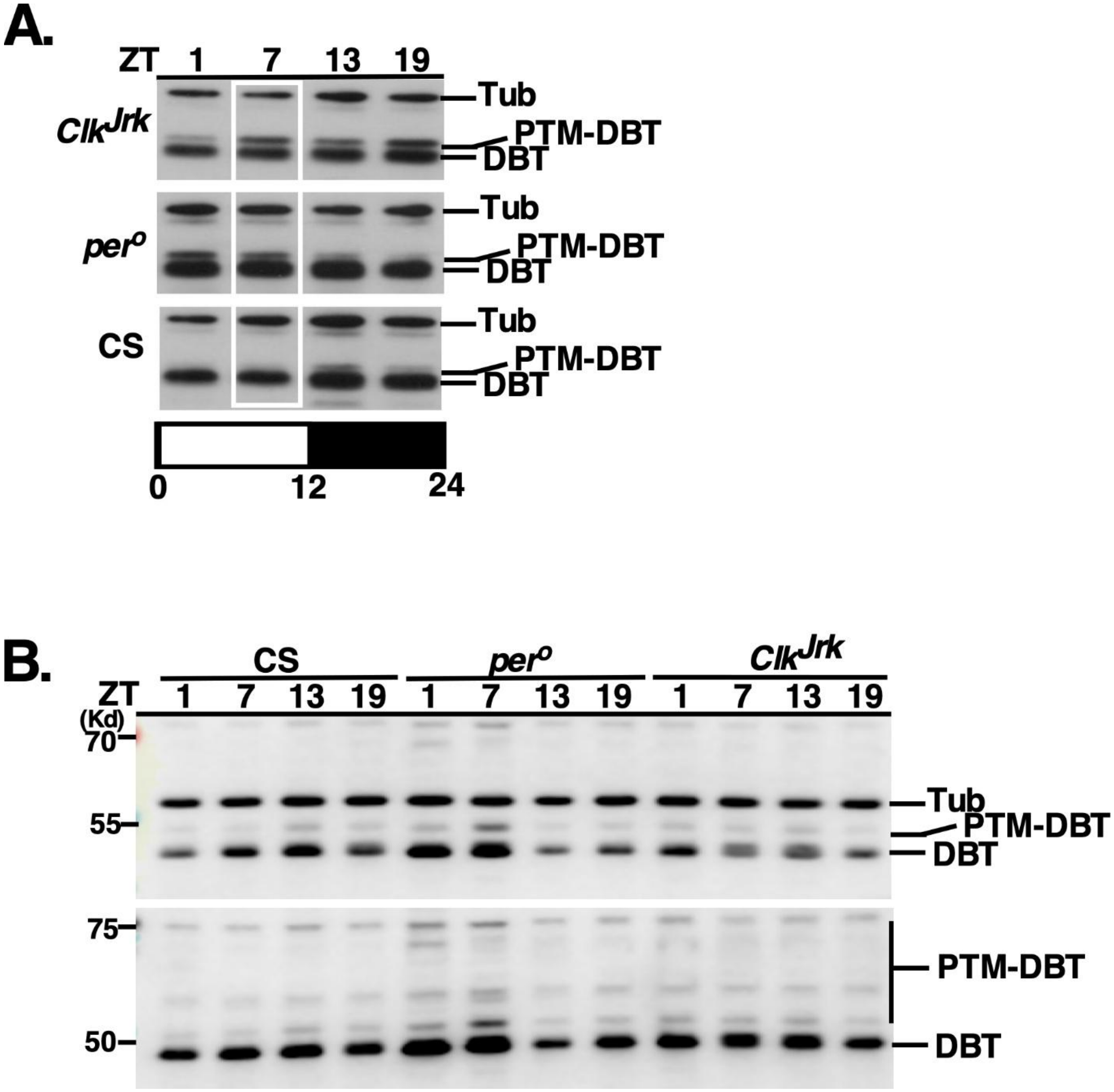


**Fig. S1. DBT with Post-Translational Modifications ((PTM-DBT) detected in young wild type (Canton S; CS)*,* $per^o$ and $Clk^{Jrk}$ flies in immunoblots, with elevated levels in the circadian mutants.**

Fly heads were harvested 3 days after collection and entrainment to a 12hr;12hr LD cycle. (A) DBT was detected along with Tubulin codetection. The white box around the ZT7 lane indicates the detection of the slow mobility form of DBT in both the $per^o$ and $Clk^{Jrk}$ genotypes but not the wild type (Canton S; CS) genotype. (B) Detection of Tubulin and DBT or only DBT levels – the latter showing that multiple slower migrating bands show elevated levels with only the DBT antibody, so they do not derive from the anti-Tubulin antibody.

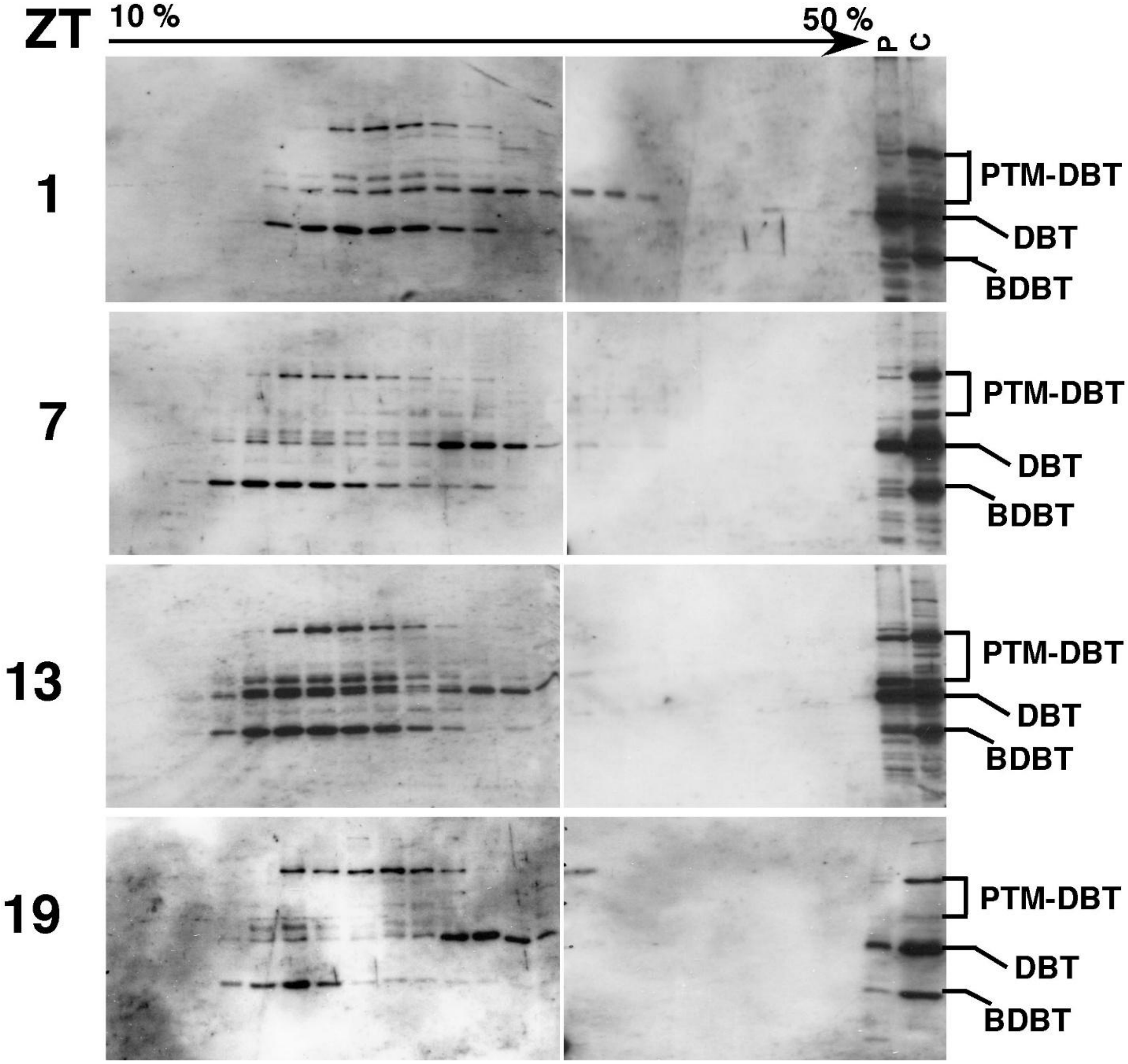


**Fig. S2. The slow mobility forms of DBT with Post-Translational Modifications (PTM) sedimented with BDBT at low density at all times of day while the most abundant fast mobility form did not.**

Heads extracts were prepared from wild type flies at each ZT time point and centrifuged at 10,000 rpm at $4^{o}C$ for 10 mins. After this centrifugation, the supernatants were loaded onto continuous sucrose gradient solution from 10% to 50%, which was subjected to ultracentrifugation. The gradient was fractionated, and the fractions were analyzed by immunoblot analysis with anti-DBT and anti-BDBT antibodies. PTM-DBTs were present in the low density fractions of the gradient together with BDBT, while the fast mobility form of DBT was more variably located. The pellet (P) is from the bottom of gradient, and crude extract (C) is total supernatant before centrifugation.

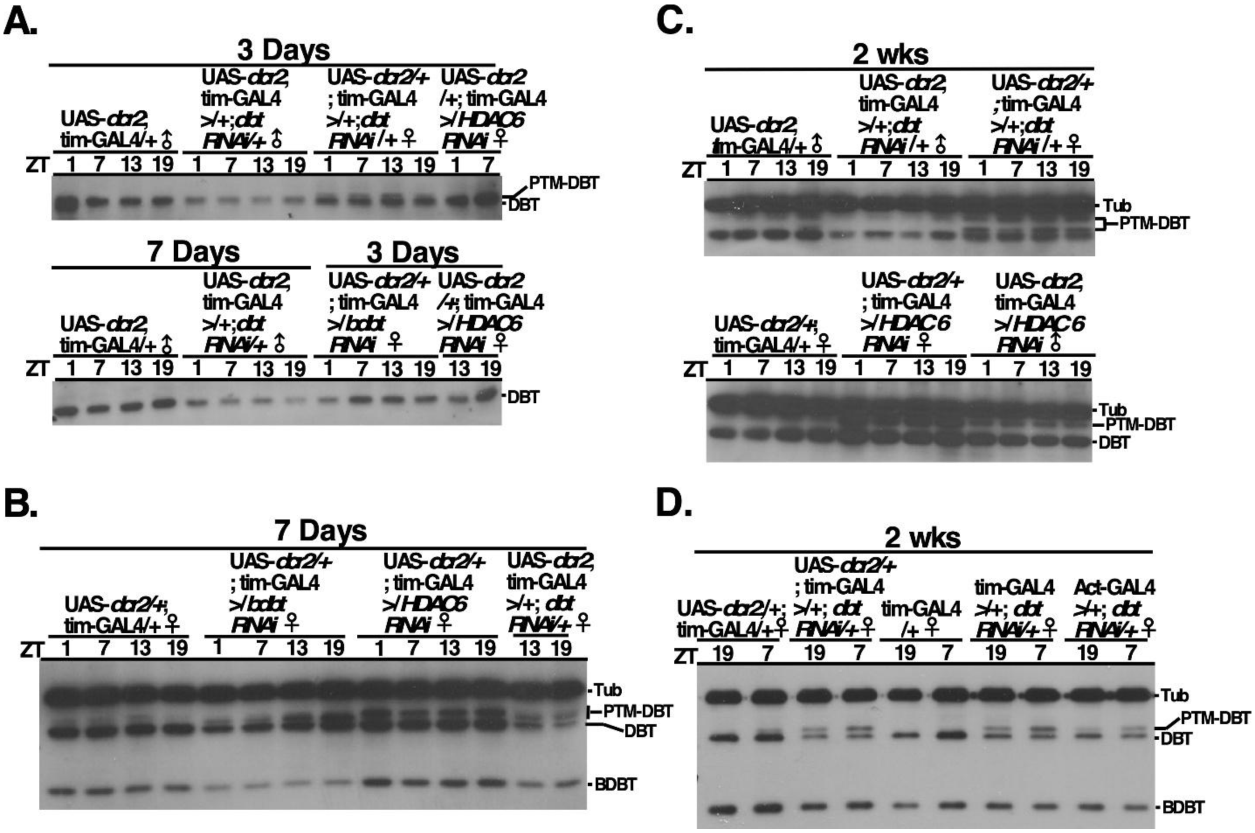


**Fig. S3. Assessment of the effects of various RNAi knock-downs on DBT at different times after collection.**

DBT knock down reduces the levels of the otherwise most abundant fast-migrating form of DBT while elevating the levels of the slightly slower migrating form of DBT. HDAC6 knock-down elevates the levels of the slightly slower migrating form of DBT without lowering the level of the otherwise most abundant form of DBT, and the slower migrating forms are elevated with longer collection times indicated above the lanes before head collections. The lowered levels of the otherwise most abundant fast-migrating form of DBT with DBT knock-down with either the tim-GAL4 or Actin(Act)-GAL4 driver indicate that the signal detected with this antibody is specific for DBT. The elevated levels of the slow migrating form with these drivers suggest that it is a modified form that may be targeted for degradation. Female flies exhibit more of the slower-migrating form of DBT with *HDAC6* RNAi than male flies.

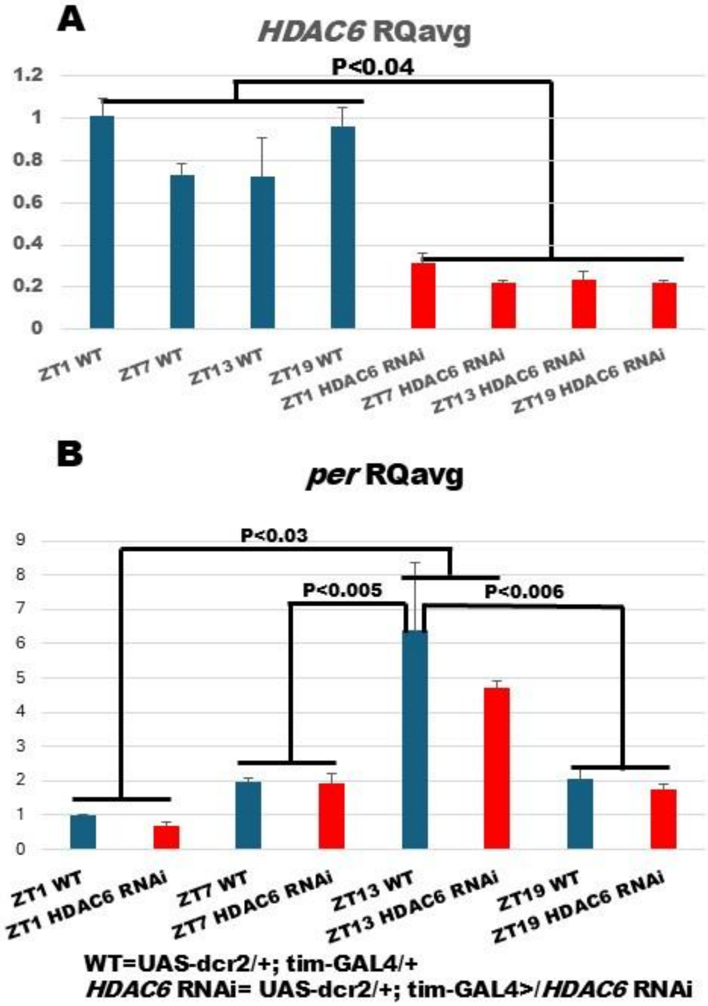


**Figure S4. Quantification of *HDAC6* and *per* RNA in the heads of wild type and the *HDAC6* RNAi knock-down genotype at 4 times (Z1, ZT7, ZT13, and ZT19) throughout the day.**

Heads were collected from the female progeny of wild type flies crossed to UAS-*dcr2*; timGAL4 flies and of UAS-*HDAC6* RNAi flies crossed to UAS-*dcr2*; tim-GAL4 flies. RNA was extracted, and the levels of *rp49, per*, and *HDAC6* RNA were detected in real time qRT-PCR reactions. The levels of *per* or *HDAC6* RNA detections were normalized to *rp49* detection levels, and each of these levels was further normalized to the average *rp49*-normalized detection for UAS-*dcr2*/+; timGAL4/+ at ZT1, which therefore had a value of 1. There were 4 replicates of each timepoint for each genotype, and the averages of these are plotted here with SEMs (Average Relative Quantification, or RQavg). (A) By One-Way ANOVA and a Tukey HD test, the *HDAC6* RNA levels did not show oscillations, but there were statistically significant differences between all Wild Type (WT) and all *HDAC6* RNAi time points in multiple comparisons, with $P<0.04$, thereby confirming the knock down. (B) An ordinary one-way ANOVA showed statistically significant differences between the levels of *per RQ* avg values ($p<0.001$). The normalized *per* levels did not differ between the WT and HDAC6 RNAi genotypes at any one time point, but the levels detected at several different time points differed significantly due to the circadian *per* oscillations in both genotypes. The statistical significances of the timepoint differences are plotted, as determined by a Tukey HSD test and multiple comparisons of the means. The oscillation in WT reached a peak at ZT13 that was higher than all other time points with statistical significance, but the peak at ZT13 in the *HDAC6* RNAi genotype was not higher than all other time points with statistical significance, so the oscillation may have been slightly blunted in the *HDAC6* RNAi genotype.

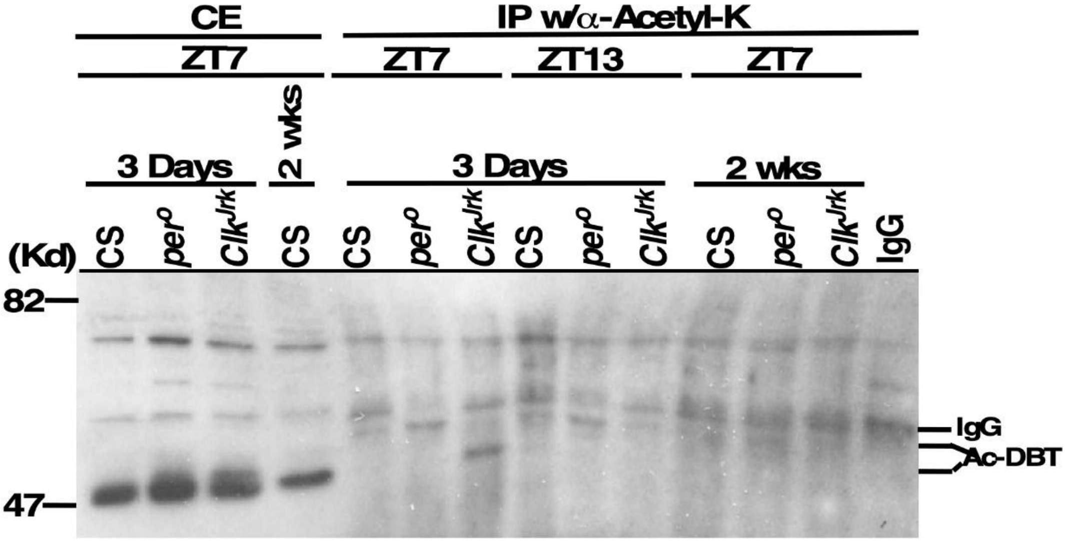


**Fig. S5. Immunoprecipitation of DBT with anti-acetyl lysine demonstrate that circadian clock mutations and aging affect the acetylation state isoform of DBT.**

A monoclonal anti-acetyl lysine antibody was used for immunoprecipitation of head extracts prepared from wild type (Canton S; CS) and clock mutant flies harvested at the indicated times after collection, and the mobility of any DBT isoforms (Ac-DBT) was assessed by immunoblot analysis on 10% SDS-PAGE polyacrylamide gels with an anti-DBT antibody. Crude extracts (CE) were also assessed.

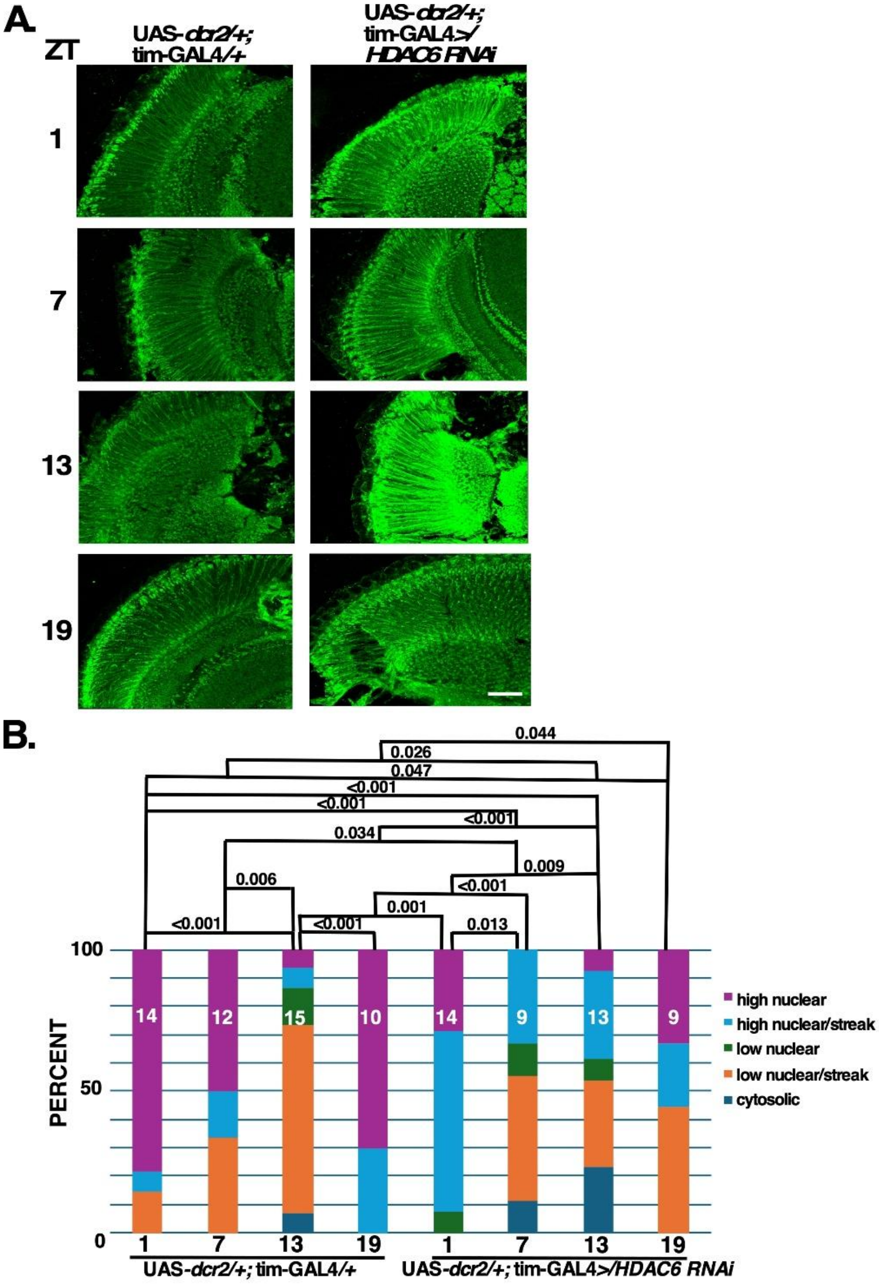


**Fig. S6. Immunofluorescent detection of DBT in the fly eyes of wild type (UAS-*dcr2*/+; tim-GAL4>/+) and UAS-*dcr2*/+; tim-GAL4>/+*HDAC6* RNAi flies**

Female fly heads were collected at ZT1, 7, 13 and 19, embedded and sectioned, with immunofluorescent detection produced with anti-DBT(#91) at a 1:5000 dilution. A) Representative fly eyes for each time point and genotype are shown for wild type (UAS-*dcr2*/+; tim-GAL4/+) vs *HDAC6* RNAi (UAS-*dcr2*/+; tim-GAL4>/*HDAC6* RNAi). B) Statistical analysis of DBT localization in wild type and HDAC6 knock down fly eyes. Multiple sections were scored by an observer blinded to sample identity for each of the 5 types of localization shown in 3 biological replicates, and the pooled analyses are plotted here with the number of images analyzed indicated in each bar. A Kruskal-Wallis test showed statistically significant differences ($p<0.001$), and all statistically significant differences between two individual samples that were detected with Pairwise Comparisons are indicated.

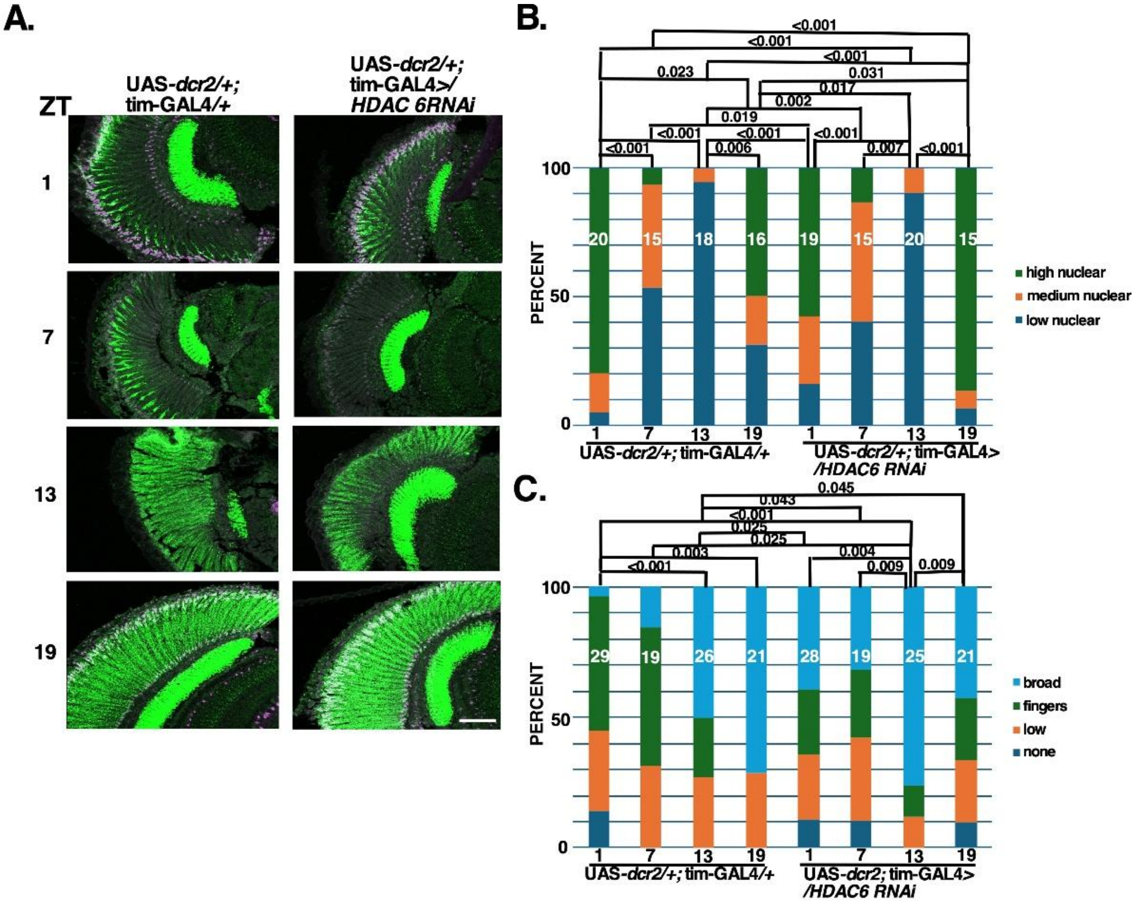


**Fig. S7. Immunofluorescent detection of PER and BDBT in the fly eyes of wild type (UAS-*dcr/+;* tim-GAL4/+) and UAS-*dcr/+;* tim-GAL4>/*HDAC6* RNAi flies**

Female fly heads were collected at ZT1, 7, 13 and 19, embedded, sectioned, with immunofluorescent detection produced with Rabbit anti-PER and Guinea Pig anti-BDBT, and imaged with anti-Rabbit IgG Alexa Fluor 568 and anti-Guinea Pig IgG Alexa Fluor 488, respectively. A) Representative fly eyes for each time point and genotype are shown for wild type (UAS-*dcr2*/+; tim-GAL4/+) vs *HDAC6* RNAi (UAS-*dcr2*/+; tim-GAL4>/*HDAC6* RNAi). (B) Statistical analysis of PER and (C) BDBT localization in wild type and HDAC6 knock- down fly eyes. Multiple sections were scored by an observer blinded to sample identity for each of the types of localization shown in 4 biological replicates for PER and 5 biological replicates for BDBT, and the pooled analyses are plotted here with the number of images analyzed indicated in each bar. A Kruskal-Wallis test showed statistically significant differences ($p<0.001$ for both PER and BDBT), and all statistically significant differences between two individual samples that were detected with Pairwise Comparisons of all samples are shown.

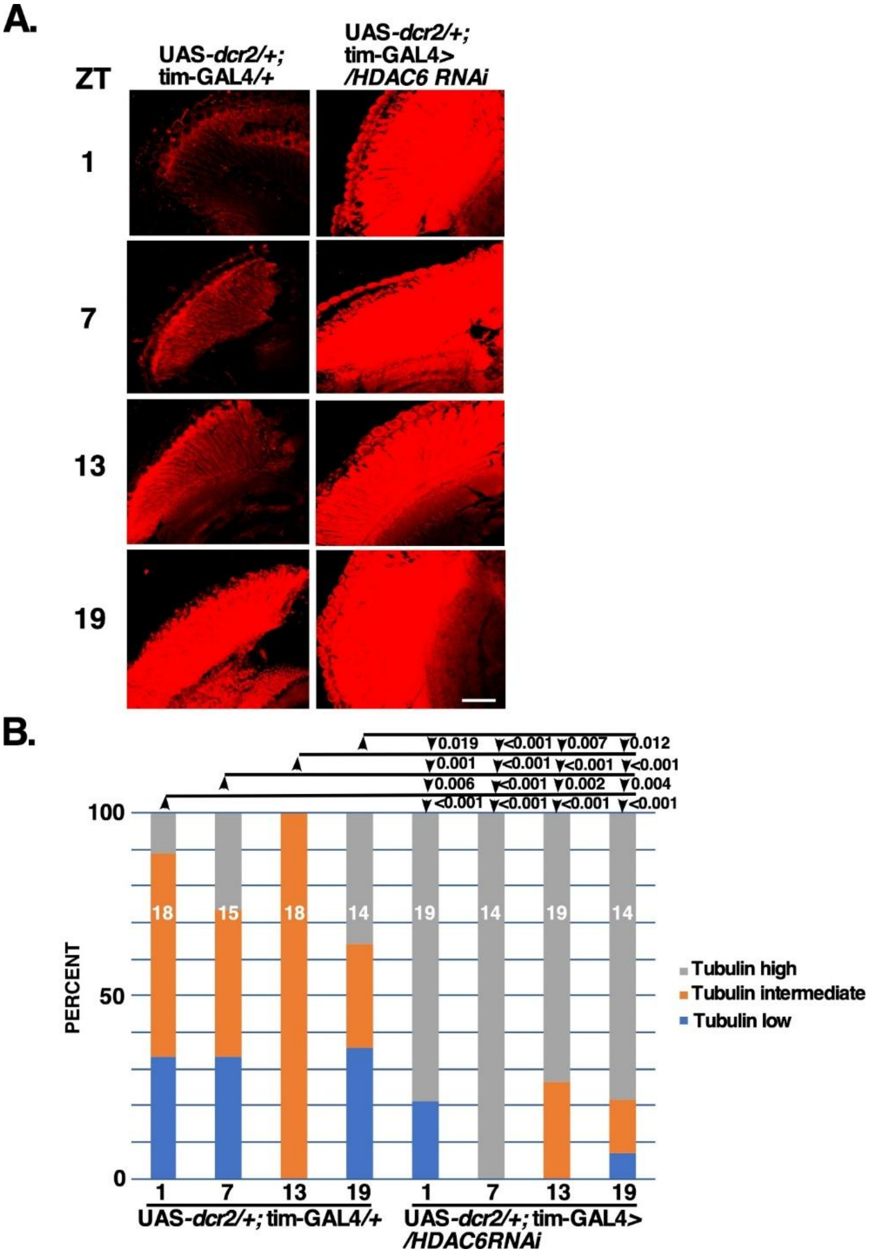


**Fig. S8. Immunofluorescent detection of Tubulin in the fly eyes of wild type (UAS-*dcr2*/+; tim-GAL4/+) and UAS-*dcr2/+*; tim-GAL4>/*HDAC6* RNAi flies**

Female fly heads were collected at ZT1, 7, 13 and 19, embedded and sectioned, with immunofluorescent detection produced with monoclonal anti-tubulin AA2. A) Representative fly eyes for each time point and genotype are shown for wild type (UAS-*dcr2*/+; tim-GAL4>/+) vs *HDAC6* RNAi (UAS-*dcr2*/+; tim-GAL4>/*HDAC6 RNAi*). B) Statistical analysis of Tubulin detection in wild type and HDAC6 knock-down fly eyes. Multiple sections were scored by an observer blinded to sample identity for each of the 3 levels shown in 4 biological replicates, and the pooled analyses are plotted here with the number of images analyzed indicated in each bar. A Kruskal-Wallis test showed statistically significant differences ($p<0.001$), and Pairwise Comparisons of all samples showed statistically significant differences between each wild type sample and all individual *HDAC6* RNAi samples. No statistically significant difference was detected for any two time points within a genotype.

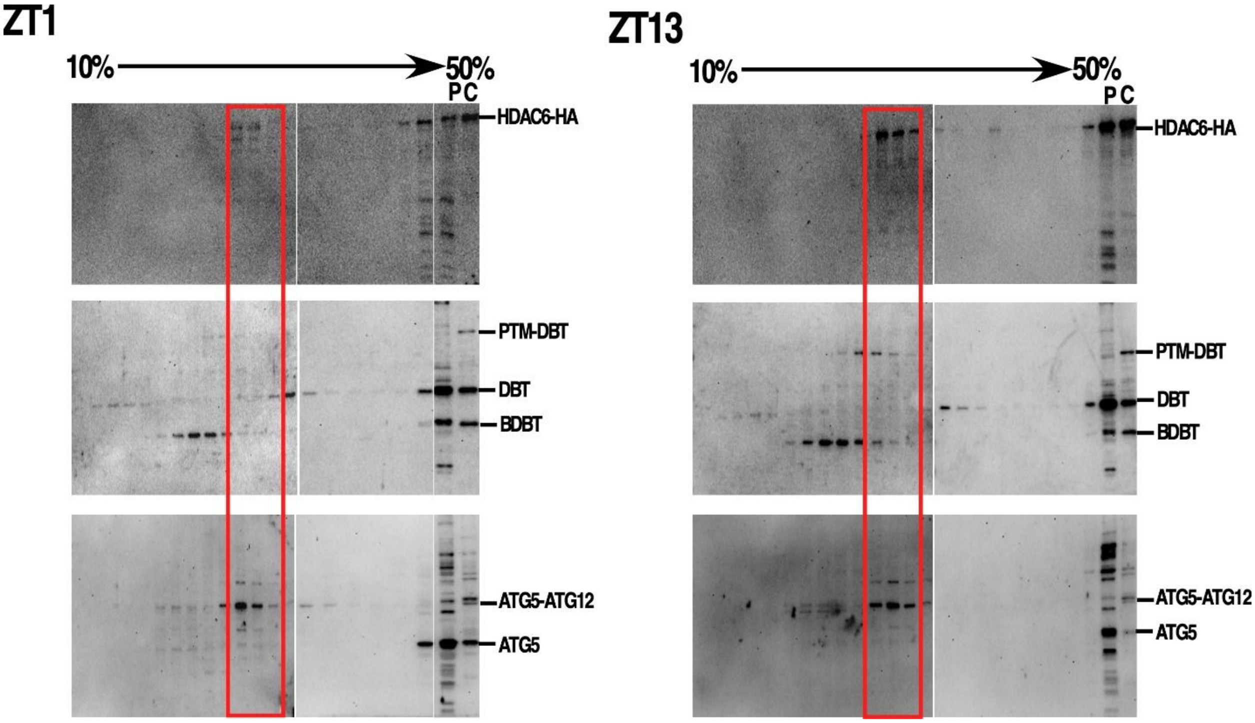


**Fig. S9. Sucrose gradient analysis of tim-GAL4>/HDAC6-HA fly head extracts harvested at ZT1 and ZT13 for HDAC6-HA, DBT and ATG5.**

The fly heads were harvested 3 days after collection from entrained flies at ZT1 and ZT13 and subjected to sucrose gradient and immunoblot analysis for HDAC6-HA, DBT, DBT with Post-Translational Modification (PTM), BDBT and ATG5, as described in the figure legend for figure S2. The endosomal fractions are indicated by the presence of ATG5 and are boxed in red.

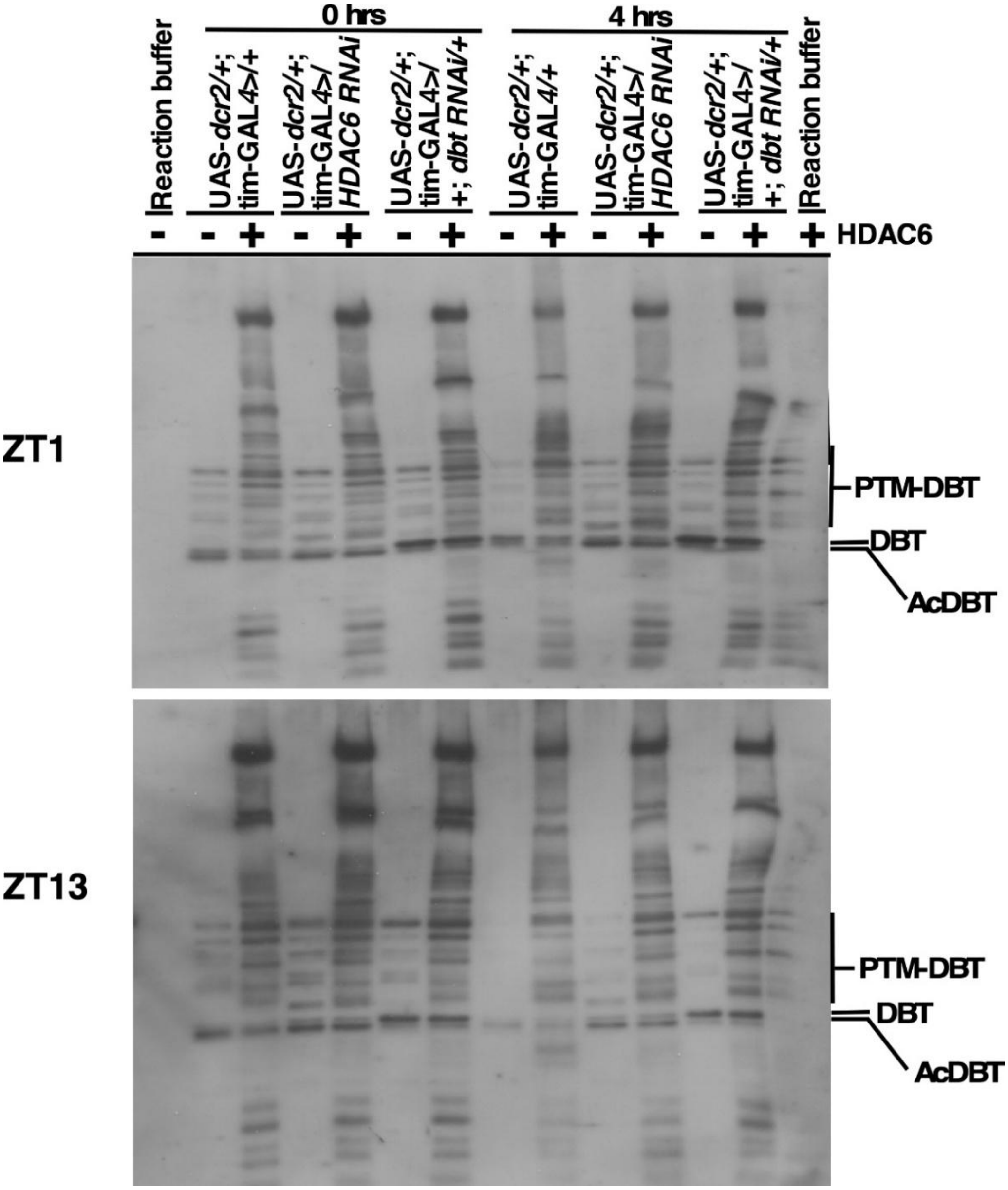


**Fig S10. Knock-down of HDAC6 in circadian cells elevates the detection of a faster migrating form of DBT that may be acetylated, with less effect on other Post-Translational Modifications (PTM), while DBT knock down in circadian cells elevates the detection of a slower migrating band.**

Female fly heads were collected from the indicated genotypes and sonicated in 1X HDAC6 reaction buffer without BSA. An aliquot of 6 μl of sonicated extract was applied to 20 μl of reaction with (+) or without (-) addition of human HDAC6. All samples were prepared on the ice, and the 0 hr timepoint was on ice until it was suspended in 1X Laemmli buffer and denatured at $95^{o}C$. A 4 hr incubation time at $37^{o}C$ was accomplished for samples on the right side of the blot before suspension in 1X Laemmli buffer. The DBT electrophoretic mobilities bracketed on the right are observed without the addition of HDAC6 and therefore do not arise from HDAC6. They mostly disappear in the 4 hr incubation for the ZT13 extracts without the addition of HDAC6. The faster migrating form of DBT is more abundant in the UAS-*dcr2*/+; tim-GAL4>/*HDAC6* RNAi genotype and less abundant in the UAS-*dcr2*/+; tim-GAL4>/+; *dbt* RNAi/+ genotype, suggesting that it arises from increased acetylation of DBT in circadian cells. The human HDAC6 was purified as a GST fusion, as was our DBT antigen, so our anti-DBT antibody recognizes GST epitopes in HDAC6**.**
